# Detecting Lipid Biosynthesis in an Atacama Salar by *In Situ* Lipid Stable Isotope Probing

**DOI:** 10.64898/2026.12.01.768749

**Authors:** Andrea E. Chen, Carolynn M. Harris, Floyd Nichols, Bavani S. Kathir, Maximiliano J. Amenabar, Alexander M. Morgan, Ashley E. Maloney, Kelsey Doiron, Sebastian H. Kopf, Comunidad Lickan Antay de Toconao, William D. Leavitt, Marisa C. Palucis

## Abstract

Understanding the origin, production, and preservation potential of lipid biomarkers on the surface of Mars is imperative for current life-detection efforts. Investigating *in situ* production of biosignatures can offer insight into microbial communities that can survive in poly-extreme environments and will aid in the development of detection strategies for targets beyond Earth. In this study, we utilize a Mars analog, Salar de Quisquiro (also known as Salar de Loyoques), in the Atacama Desert to perform *in situ* lipid hydrogen stable isotope probing experiments in sediments. The enrichment of deuterated water in newly synthesized bacterial lipids provides constraints on apparent microbial generation times and can distinguish between active and fossilized lipids. We observe deuterium incorporation at two incubation locations corresponding to average generation times of 144 ± 6 and 693 ± 30 days, but these values are highly variable at the compound-specific level (24 days to ∼3.3 years). These results are the first *in situ* estimates of bacterial lipid growth in a hypersaline system and demonstrate the utility of this method in Mars analogs and its potential to be applied on future planetary missions.

**Plain Language Summary:** Scientists search for signs of life, called biosignatures, on Mars and other planets to learn how life began and whether it exists elsewhere. Scientists study Earth analogs like the Atacama Desert, which is hyperarid and hypersaline, conditions similar to Mars. Lipids are found in all living things and can be preserved for millions of years. We measured the uptake of deuterium, a heavy isotope of hydrogen, to estimate microbial growth rates, and to distinguish recently produced lipids from long-preserved ones. Our results show that microbes in hypersaline sediments grow relatively slowly, with average turnover times of 144 to 693 days, though rates vary widely in specific lipids. These are the first measurements of lipid growth directly in the field and demonstrate that this method can be applied to measuring microbial activity beyond Earth.

**Key Points:**

- Quantifying lipid biosynthesis rates in Mars-analog environments aids the development of biosignature detection strategies for future missions to Mars and other exploration targets
- *In situ* lipid hydrogen stable isotope probing (LH-SIP) experiments can detect slow-growing microbes in hypersaline, poly-extreme conditions, and may be implementable on Mars
- The rate of deuterium incorporation into lipids records a range of biological turnover times, from subannual to decadal

## 1 Introduction

Robotic missions to Mars have been motivated by efforts to determine whether Mars hosts or once hosted the requirements for Earth-like life (Hays et al., 2016). Mars was once characterized by an abundance of liquid water and ice (Acuña et al., 1998), but the evaporation of near-surface waters during the Hesperian (∼3.7 Gya) led to the formation of evaporite deposits (e.g., sulfates, carbonates, and chlorides; Orosei et al., 2018; Royer et al., 2025). The current Amazonian period is characterized by hyperarid and cold conditions (∼0 °C; Fukushi et al., 2019), along with low chemical weathering and erosion rates, which may enhance long-term preservation (Carr & Head, 2010; Carrier et al., 2020). Exploring environments on Earth with conditions similar to those on Mars provides a unique opportunity to understand and quantify biosignatures under poly-extreme conditions, helping guide the selection of sites most likely to harbor biomarkers.

The Atacama Desert in northern Chile has experienced extreme aridity since the Pleistocene (Amundson et al., 2012; Ebeling et al., 2016; Hartley & Chong, 2002), with average precipitation of less than 25 mm/yr (Risacher et al., 2003). The Atacama also has high salinities more than seven times that of seawater (up to 260 parts per thousand, ppt) and perchlorate levels up to 4 parts per million (ppm) (Harris et al., 2022; Risacher et al., 2003). High elevations in the Atacama Desert experience enhanced UV exposure and diurnal temperature fluctuations, mirroring the conditions on Mars due to its thin atmosphere (Aerts et al., 2020). In an Atacama salt flat (or *salar*), Wilhelm et al. (2017) observed xeropreservation of functionalized fatty acids, where low water availability hinders enzymatic activity and preserves labile compounds. Life in ancient lake systems on Mars may have resembled extant extremophiles from Atacama salars (Amundson et al., 2012).

Biosignatures are features characteristic of life, such as complex organic matter or specific concentrations of essential elements (Neveu et al., 2018). While DNA, RNA, and proteins can be employed as targets, they are easily degraded, limiting their preservation potential. Lipids are attractive biomarkers for life, as all domains of life are composed of lipids, and their hydrocarbon core can persist and retain diagnostic information for over 10^8^ years (Briggs & Summons, 2014; Finkel et al., 2023; Georgiou & Deamer, 2014). More specifically, fatty acids which are long hydrocarbon chains attached to a carboxylic acid group (–COOH; Willers et al., 2015) are commonly studied since their presence indicate recent activity. Few studies have characterized biosynthesis rates in poly-extreme environments due to low biomass in natural systems and a lack of consensus around *in situ* measurements for growth (Rousk & Bååth, 2011). Instead, laboratory-based cultures are used, which can be biased toward rapidly growing species and may be unrepresentative of natural growth (Caro et al., 2023). Here, we apply a novel technique referred to as lipid hydrogen stable isotope probing (LH-SIP), which couples lipid biomarker analysis and hydrogen stable isotope probing (SIP) by measuring deuterium (^2^H) uptake in lipids that have been incubated in deuterated water (^2^H_2_O) (Figure S1; Caro et al., 2023; Harris et al., 2026; Kopf et al., 2015). LH-SIP has broad applications since hydrogen is incorporated into newly synthesized biomolecules across diverse microorganisms. This technique allows us to use relatively short incubation times (days) to detect microbial activity in low-biomass environments (Caro et al., 2023).

While Martian rovers can detect organic compounds, such as the Scanning Habitable Environments with Raman and Luminescence for Organics and Chemicals (SHERLOC) instrument on *Perseverance* (Murphy et al., 2026), it cannot distinguish between extinct and extant life. This distinction has been a goal in planetary exploration since the Mars Viking Labeled Release (LR) experiment, which attempted to detect active metabolism. Its positive result is generally attributed to be oxidative chemical reactions with the Martian soil (Levin & Straat, 2016). LH-SIP offers a promising alternative by detecting the active incorporation of labeled substrates into biomass of slow-growing communities even when taxonomic information is limited (Caro et al., 2023).

## 2 Methods

### 2.1 Site description

Salar de Quisquiro (also known as Salar de Loyoques) is an 80 km^2^ active salt flat that contains 5 km^2^ of surface brine and is situated in the eastern Andean highlands (Figure 1). The salar occupies a tectonic depression in the La Pacana caldera, which formed during the subduction of the Nazca plate beneath the South American plate (Aránguiz-Acuña et al., 2024; Delgado & Pavez, 2015; Gardeweg & Ramirez, 1987; Risacher et al., 2003). The caldera formed from the eruption of the Atana Ignimbrite ∼4 Ma and later experienced resurgent doming and volcanism (Gardeweg & Ramirez, 1987). After the onset of arid conditions in the late Pliocene (Ebeling et al., 2016; Hartley & Chong, 2002), the basin evolved into an evaporitic system (Amundson et al., 2012). This salar sits 4,150 meters above sea level and receives ∼150 mm of precipitation per year (Aránguiz-Acuña et al., 2024; Risacher et al., 2003). It has a mean annual temperature of ∼1 °C, with an average daily maxima of 18 °C in the summer and -9 °C in the winter (Morales et al., 2023). Shallow brine pools, dominated by halite and gypsum, overlie felsic Pliocene Atana and Toconao ignimbrites (Delgado & Pavez, 2015; Kay et al., 2010; Lindsay et al., 2001). This sequence of evaporites overlying volcanic bedrock is broadly similar to that of Mars (Flahaut et al., 2017). However, the Andean bedrock is intermediate to felsic (Stoertz & Ericksen, 1974), whereas the Martian crust is predominantly basaltic (Tanaka et al., 2014). LH-SIP incubations were performed *in situ* at two sites within a surface pool at the northeast corner of Salar de Quisquiro: Site A (23.2410836° S, 67.2489684° W) and Site B (23.2411770° S, 67.2496936° W) (Figure 1). The sites were selected since they had differing salinities within the same pool: 98.6 ± 0.1 PSU at Site A and 129.9 ± 0.1 PSU at Site B.

**Figure 1.**
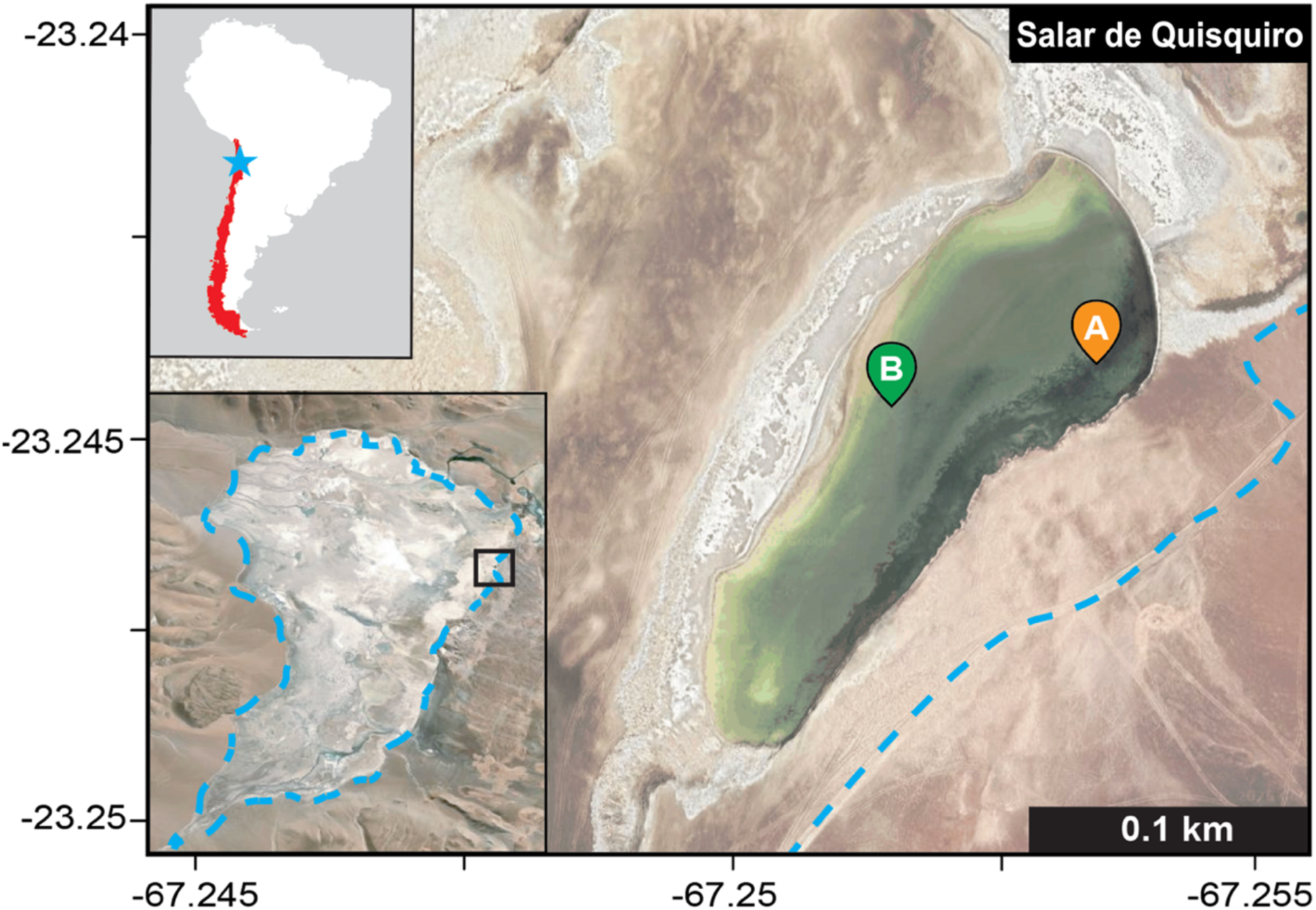
Location of incubation experiments at Salar de Quisquiro. Map of South America (top left) with Chile in red, and a blue star indicating the location of Salar de Quisquiro. Salar de Quisquiro sits at ∼4,150m and is outlined in blue (bottom left). Incubations were performed at two locations within the surface pool, Site A (23.2410836° S, 67.2489684° W) and Site B (23.2411770° S, 67.2496936° W).

### 2.2 Experimental setup

The LH-SIP incubation methods were modified from Caro et al. (2023) and performed *in situ* at Sites A and B at Salar de Quisquiro. 30 g of near-surface sediment (2 to 8 cm depth) was combined with 20 mL of shallow (∼2 cm) overlying salar water that had been enriched with 99.5% ^2^H_2_O to ∼0.5 at% (δ^2^H ≈ 31,250‰ VSMOW). The tubes were submerged in the salar water and incubated in the field at three time points (0, 1 and 2 days) to experience natural temperature fluctuations (Figure S1). We also incubated two types of controls: a killed control (sediment stored at -20 °C and autoclaved to terminate activity) that was amended with the ^2^H-enriched tracer solution, and live sediments amended with unlabeled salar water. Preliminary data from controls treated under the same conditions (Harris et al., 2026) showed no detectable ^2^H incorporation, supporting the idea that freezing suppressed microbial activity. The incubations were terminated at each time point by placing the tubes into a cooler with freezer packs and then stored at -20 °C. The samples were shipped to Dartmouth and stored at -80 °C prior to analysis.

### 2.3 Water isotope analysis

Labeled waters were analyzed for δ^2^H at the Stable Isotope Laboratory at Dartmouth College on a dual inlet isotope ratio mass spectrometer (IRMS; Thermo Delta Plus XL) coupled to an H-Device for water reduction to H_2_ by chromium powder at 850 °C (Kopec et al., 2018). The δ^2^H values were corrected using internal laboratory standards that consisted of melted South Pole Ice (SPI; -270‰ vs. VSMOW) and melted core water from the Antarctic (-378.5‰ vs. VSMOW).

All ^2^H/^1^H ratios are reported in delta notation (δ^2^H, ‰) relative to VSMOW-SLAP (Eq. 1)

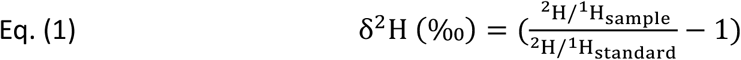

We converted our isotope values from δ notation on the VSMOW-SLAP scale to fractional abundance (F) by using R_VSMOW_ (Eq. 2, 3) (National Institute of Standards and Technology).

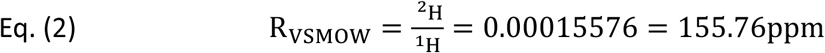

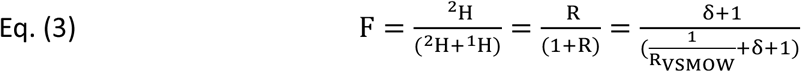

Pore water present in the sediment diluted the labeled incubation waters to 2,860 ± 298 ppm ^2^H (0.29 ± 0.03 at%; ∼17,400‰) at Site A, and 2,370 ± 419 ppm ^2^H (0.24 ± 0.04 at%; ∼14,300‰) at Site B, and these values are used for all growth rate calculations.

### 2.4 Lipid extraction and characterization

Sediments from the LH-SIP incubations were extracted for bacterial lipids with a modified Bligh-Dyer protocol (Caro et al., 2023; Lengger et al., 2012). Solid-phase extraction with silica gel columns (Zhou et al., 2020) was used to separate the intact polar lipids (IPL) fraction, in which head groups remain intact, from the core lipid (CL) fraction, in which head groups have been cleaved. We analyzed the IPL fraction which represents recently synthesized biomass from live cells (Lipp et al., 2008). Active IPL synthesis during the incubation can thus be tracked via the incorporation of ²H from the enriched water into the lipid structure. We isolated the fatty acid esters (e.g., phospholipids, glycolipids, triglycerides), which were then transesterified to fatty acid methyl esters (FAMEs) using sodium hydroxide in anhydrous methanol (Griffiths et al., 2010). FAMEs were analyzed using a gas chromatograph-mass spectrometer (GC-MS; Agilent 6890 GC coupled to a 5973 Inert Mass Selective Detector) with an Rxi-5Sil MS GC capillary column (30 m, 0.25 mm ID, 0.25 µm). Helium was used as a carrier gas at 1.3 mL/min. The GC oven was held at 100 °C (2 min), ramped at 20 °C/min to 130 °C, then at 6 °C/min to 280 °C, and finally at 3 °C/min to 320 °C. Quantification was performed using an external C19:0 FAME standard, for which a dilution series was prepared to generate a calibration curve. The nomenclature for FAMEs is z-x:y, where x is the number of carbons in the fatty acid skeleton, y is the number of double bonds and their positions (if known), and z- is a prefix describing structural features of the compound, such as branching, methylation, and cyclization.

### 2.5 Fatty acid δ^2^H analysis

The δ^2^H composition of the five most abundant IPL-fraction FAMEs (each >5% relative abundance) was determined by gas chromatography-pyrolysis-isotope ratio mass spectrometry (GC-P-IRMS) at the University of Colorado at Boulder Earth Systems Stable Isotope Lab (CUBES-SIL). Major compounds were identified by retention time relative to a 37-component FAME standard (Supelco). The IRMS (Thermo Scientific 253 Plus) was coupled via an IsoLink II interface to a Trace 1310 GC and operated in continuous-flow mode for compound-specific hydrogen isotope measurements. Hydrogen isotope values were measured relative to an H_2_ reference gas and calibrated to the VSMOW scale. Isotope ratios were corrected for the hydrogen added during derivatization to FAMEs (Supplementary Information S1). The δ^2^H composition of the methanol used for base-catalyzed transesterification was determined by derivatizing phthalic acid of known hydrogen isotopic composition (from Arndt Schimmelmann, Indiana University) with the anhydrous methanol reagent used during extractions. The resulting phthalic methyl ester was analyzed by GC-P-IRMS, and a correction was applied to all values.

### 2.6 Lipid biosynthesis rate calculations

Calculations for ^2^H-uptake into lipids are determined using Eq. 4 (Caro et al., 2023; Kopf et al., 2016),

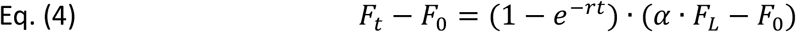

where F_0_ and F_t_ are the fractional abundance of ^2^H in each fatty acid at time zero and time t respectively, and F_L_ is the fractional abundance of ^2^H in the ^2^H-labeled salar water. The biosynthesis rate (r) is defined in 1/days, and the duration of the incubation (t) is in days. The assimilation efficiency (α) represents the fraction of lipid-bound hydrogen derived from water rather than from organic substrates and depends on the dominant metabolism. Assuming a predominantly heterotrophic community we used an assimilation efficiency of 0.7 ± 0.2 (mean ± standard error; Caro et al., 2023), which is in the reported heterotrophic range of 0.4 to 0.9. Although the presence of phototrophs could shift the community value closer to 1.0, any such shift would likely remain within the stated uncertainty. From our incubation experiments, we calculated the lipid production rate (r), maximum growth rate (μ), and minimum generation time (T_G_) (Eqs. 5-7) for each lipid compound.

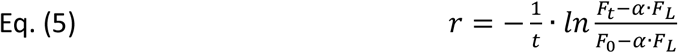

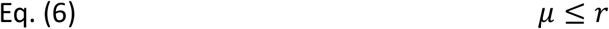

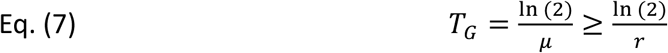

The minimum ^2^H uptake (F_t_ - F_0_) necessary to detect growth at the 2σ level is 0.472 ppm ^2^H (∼3‰, VSMOW) (Supplementary Information S3). To evaluate the detection limits of our LH-SIP experimental design, we performed a sensitivity analysis (Supplementary Information S3) based on the labeling strength (0.29 ± 0.03 at % ^2^H at Site A and 0.24 ± 0.04 at % ^2^H at Site B), following the framework of Harris et al. (2026). Assuming a plausible range of Δ^2^H enrichments (2 to 156 ppm ∼= +10 to 1,000‰), these incubations are sensitive to apparent generation times ranging from 2 days to 3.7 years at Site A and 2 days to 4.6 years at Site B.

## 3 Results and Discussion

### 3.1 Lipid distributions and generation times

We detected IPL-derived fatty acids (FAs) at both incubation sites, indicating the presence of living or recently dead (within days) bacterial cells (Harvey et al., 1986; White et al., 1979). Site A was dominated by *n-*C_16:0_ and C_18:1_ cis-11 (29% and 27%, respectively), while Site B was dominated by C_18:2_ cis-9,12 and C_18:1_ cis-11 (35% and 27%, respectively) (Figure 2). Lipid distributions did not significantly change over the incubation period (Figure S4; Supplementary Information S4). Saturated FAs such as *n-*C_16:0_ are ubiquitous in all domains of life (Harwood & Russell, 1984), but are particularly abundant in bacteria (Lange et al., 2014). Monounsaturated fatty acids (MUFAs; one double bond) like C_16:1_ cis-9 and polyunsaturated fatty acids (PUFAs) like C_18:2_ cis-9,12 are consistent with production by cyanobacteria and algae (Martínez-Pabello et al., 2026; Willers et al., 2015). Similar lipid profiles have also been identified elsewhere in the region. Gypsiferous soils in the Yungay region were similarly dominated by *n*-C_16:0_ and *n*-C_18:0_ FAs (Sutter et al., 2007; Wilhelm et al., 2017). In a halite unit at Salar Grande, FAs showed an even-over-odd predominance with *n*-C_16:0_ as the most abundant compound (Sánchez-García et al., 2018), similar to our C16- and C18-dominated samples.

**Figure 2.**
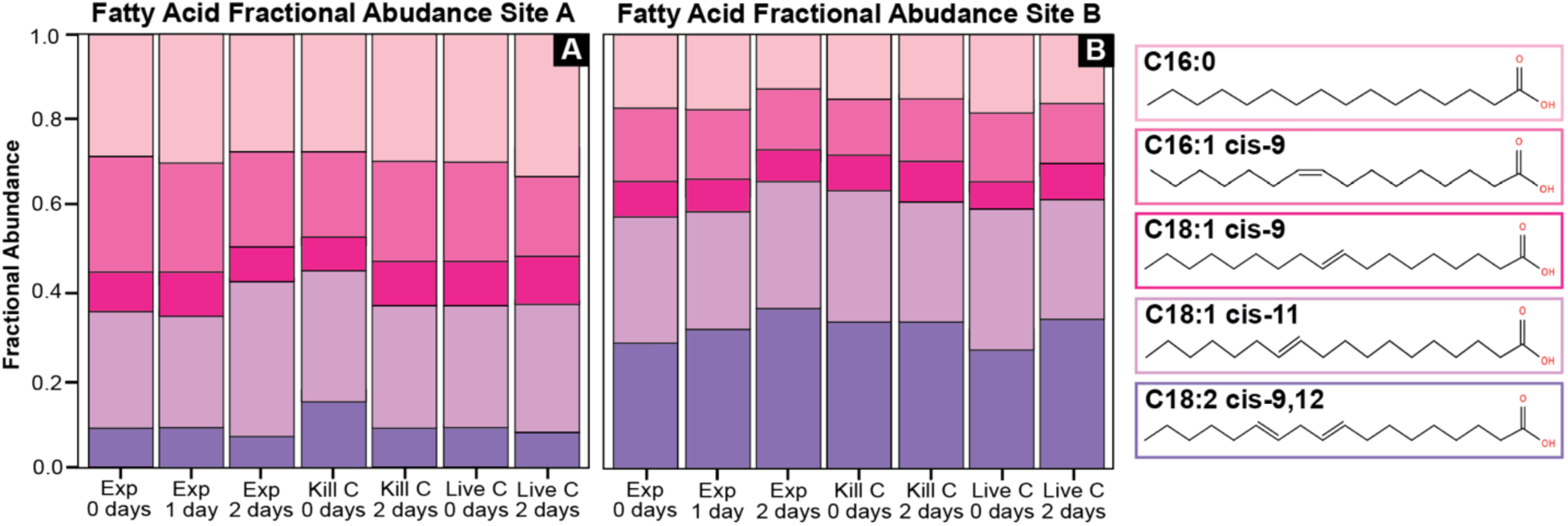
Fractional abundance of IPL-derived fatty acids in experimental replicates and controls. No major shift in lipid composition occurred during the incubation interval (Supplementary Information S4).

We monitored the uptake of the ^2^H labeling solution into the five most abundant FAs (each >5% relative abundance) from the IPL fraction (*n-*C_16:0_, C_16:1_ cis-9, C_18:1_ cis-9, C_18:1_ cis-11, C_18:2_ cis-9,12). The amount of ^2^H label taken up by lipids over the 2-day incubation interval corresponds to abundance-weighted mean apparent generation times of 144 ± 6 and 693 ± 30 days for Sites A and B, respectively (Figure 3; Table S3). The slower average ^2^H-uptake at Site B may have been influenced by differences in local geochemistry or microbial community. The compound that showed the slowest turnover (C_18:2_ cis-9,12) had a relative abundance of 9% at Site A but 35% at Site B, contributing to the slower average turnover at Site B. Site B also had higher salinity (98.6 ± 0.1 PSU at Site A; 129.9 ± 0.1 PSU at Site B) and lower dissolved oxygen (3.6 ± 0.01 mg/L at Site A; 2.9 ± 0.01 mg/L at Site B), both of which may impose physiological stress on microbial communities (Table S1). These observations are consistent with findings from Paris et al. (2023), who demonstrated that microbial anabolic activity decreases exponentially with increasing salinity (decreasing water activity) in hypersaline brines.

**Figure 3.**
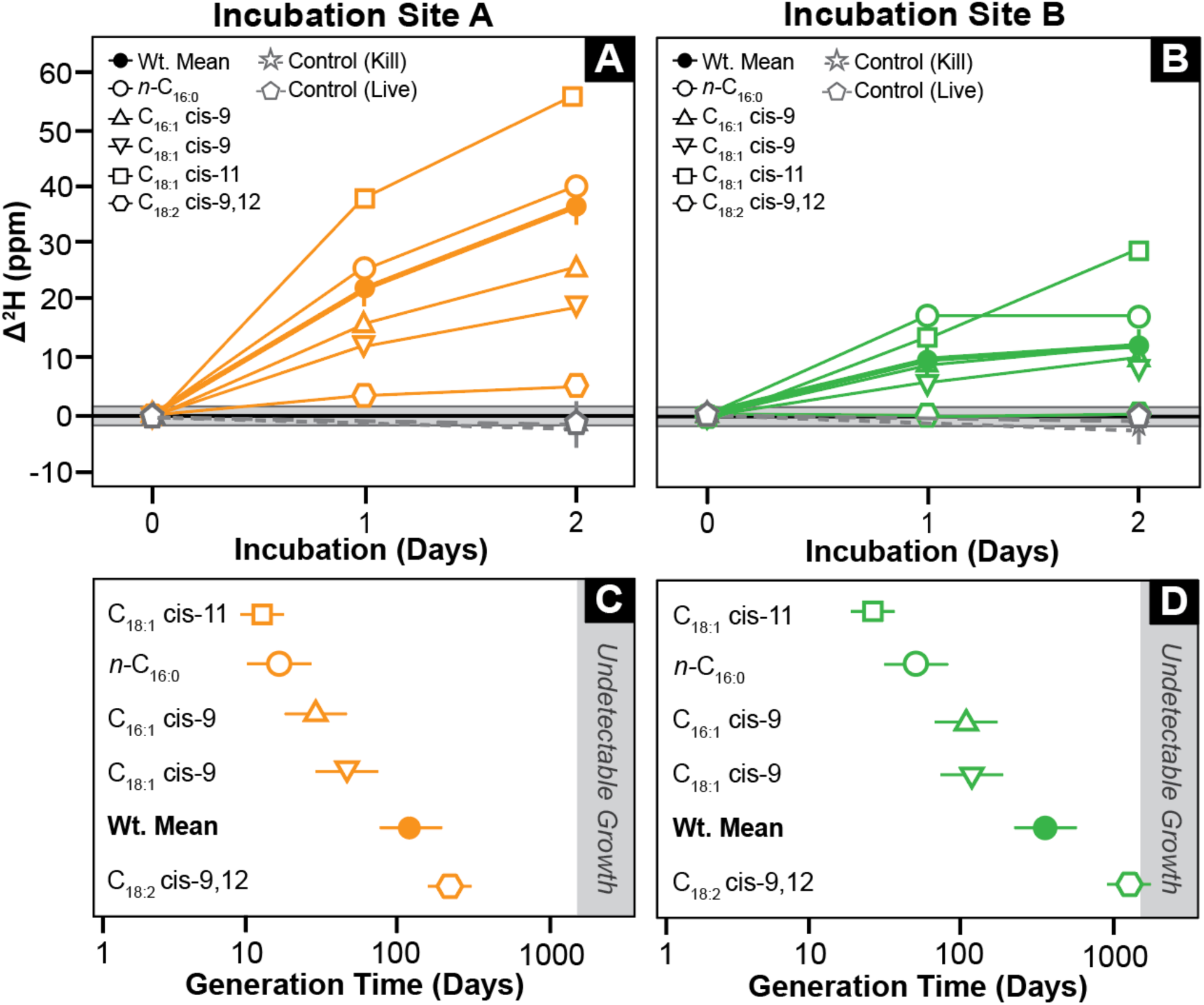
Δ^2^H enrichment, defined as the change in fractional abundance of ^2^H (F; ppm) relative to the start of the incubation, for experimental samples and controls (killed and live) over the course of 2 days at (A) Site A and (B) Site B. Compound-specific and aggregated (abundance-weighted) apparent generation times were calculated using the Δ^2^H over the 2-day incubation for (C) Site A and (D) Site B. The shaded region indicates growth that is too slow to be detected by our SIP incubations. Points represent means across biological replicates, and error bars indicate propagated error from experimental and analytical replication.

The apparent generation times we calculated for individual FAMEs ranged from 24 days to 1,210 days (∼3.3 years). For a given compound, rank order of apparent generation times were similar between the two sites, with certain compounds consistently incorporating the ^2^H-label more rapidly than others, suggesting differential lipid turnover among lipid pools or source organisms (Table S2). Although LH-SIP has limited taxonomic specificity since many bacteria produce the same fatty acids, growth rates at broad taxonomic levels can still be inferred from prior fatty acid studies (Caro et al., 2023). For example, *n-*C_16:0_ consistently exhibited some of the fastest rates (35 ± 6 days at Site A and 82 ± 8 days at Site B), suggesting that fatty acid-producing bacteria facilitate more rapid ^2^H uptake. In contrast, the PUFA C_18:2_ cis-9,12 consistently showed generation times about an order of magnitude slower, at 358 ± 49 and 1,210 ± 96 days at Sites A and B, respectively. We hypothesize that in this environment long-chain saturated FAMEs (*n-*C_16:0_) are associated with chemoheterotrophs (Harwood & Russell, 1984), which derive energy and carbon from the oxidation of organic substrates. Chemoheterotrophs consume organic compounds for carbon, making it more metabolically efficient than carbon fixation (Yang et al., 2000). Lipid biosynthesis in chemoheterotrophs is closely coupled to substrate uptake and respiration, enabling efficient allocation of carbon and supporting faster biomass accumulation and lipid turnover (Chen & Jiang, 2017). Additionally, the absence of double bonds in saturated FAs allows cells to maintain membrane rigidity under environmental stresses such as increased salinity, contributing to more rapid biosynthesis (Chwastek et al., 2020; Gibson et al., 2005). On the other hand, MUFAs and PUFAs are commonly linked to cyanobacteria and algae, which are photoautotrophs that fix carbon via oxygenic photosynthesis (Sánchez-García et al., 2018; Volkman et al., 1980; Wierzchos et al., 2013). In these taxa, biomass production depends on the energetically demanding fixation of CO₂ via the Calvin cycle, which requires ATP to generate organic carbon from inorganic sources (Chen & Jiang, 2017). Photoautotrophic growth can be constrained by environmental factors such as light availability and CO₂ supply and is often slower and more resource-intensive than chemoheterotrophic growth (Yang et al., 2000). These differences in metabolisms may explain the slower ^2^H incorporation rates observed in PUFAs.

### 3.2 Comparison to other environments

Estimates of fatty acid turnover via LH-SIP methodology are rare, particularly in the field, with most turnover rates from ²H-labelling methods being derived from laboratory experiments (Figure 4, Table S6). LH-SIP experiments in bacteria and fungi in forest, grassland, and tundra soils showed faster fatty acid turnover times (14 to 45 days; Caro et al., 2023), and also captured ²H incorporation across a broader range of FAs, likely reflecting more diverse lipid-producing communities in these less extreme soils. In our hypersaline sediment, both metabolic activity and lipid diversity become increasingly constrained, resulting in fewer fatty acids contributing measurable isotopic uptake. This pattern is consistent with Paris et al. (2023), who found that low water activity reduced taxonomic richness and concentrated microbial activity in a narrower subset of taxa. When comparing the tundra environment in Caro et al. (2023) to our salar, we see different overall turnover times, but similar patterns in the relative biosynthesis rates of specific FAs. In both environments C_18:2_ cis-9,12 consistently showed turnover about an order of magnitude slower than *n-*C_16:0_ and the MUFAs. LH-SIP incubations of FAs in permafrost cores from Alaska reported rates more similar to our experiments, from 91 to 338 days (Caro et al., 2025). Beyond FAs, in a setup similar to ours, *ex situ* incubations of archaeal GDGTs from hot spring sediments revealed slow lipid turnover, with generation times of 8 to 20 years (Harris et al., 2026). Studies using DNA-SIP on forest and grassland soils generally indicated faster biomolecule turnover, with estimated generation times from 2 to 48 days (Li et al., 2018; Wang et al., 2021). However, DNA-based methods may be biased toward faster-growing organisms, because cells undergoing substantial DNA replication are more likely to be captured with higher frequency than slower-growing organisms (Caro et al., 2023). Taken together, these comparisons place microbial growth in salar sediments toward the slower end of the spectrum, but within the range of generation times observed in other extreme environments (Figure 4, Table S6). One limitation of LH-SIP is that variation in biosynthesis rates cannot be resolved at the cell or species level, which could be addressed with SIP-NanoSIMS (Caro et al., 2024, 2025). Additionally, LH-SIP alone cannot distinguish carbon sources, so a dual-SIP approach combining ^2^H_2_O and ^13^C-labeled substrates could differentiate heterotrophic from autotrophic activity and reveal whether a community is growing on native organic matter or on the added ^13^C substrate (Huguet et al., 2017; Wegener et al., 2012; Wu et al., 2018). We plan to pursue both approaches in future studies.

**Figure 4.**
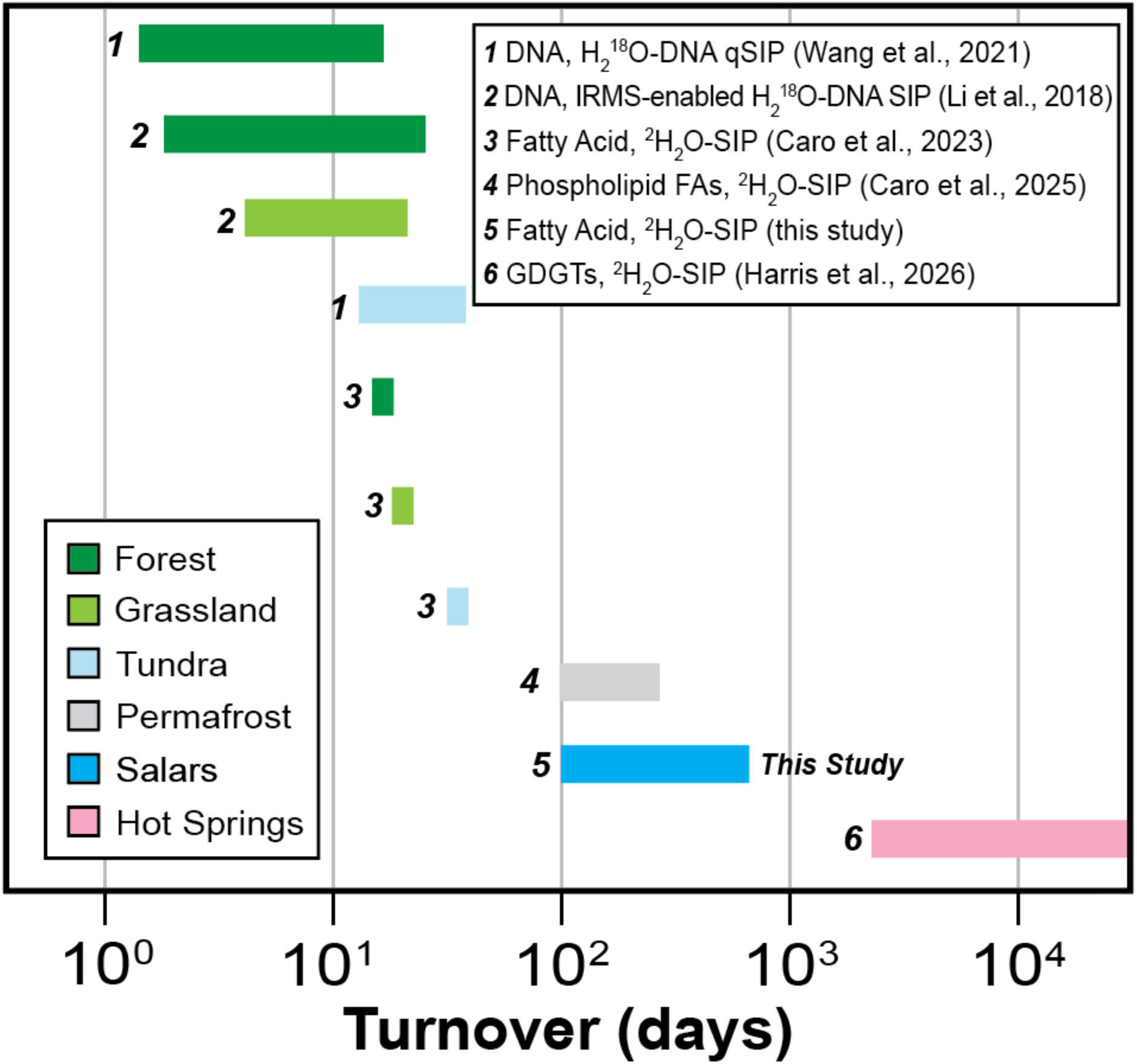
Reported turnover times for DNA and lipids from diverse terrestrial environments, including surface sediments, soils, permafrost cores, and hot springs (denoted by bar color). Times range from hours (DNA in terrestrial soils) to tens of years (hot spring sediment). All lipids included are bacterial fatty acids, except for the archaeal glycerol dialkyl glycerol tetraethers (GDGTs). Methods (indicated by symbol shape) include various stable isotope probing (SIP) approaches. The blue star represents the abundance-weighted apparent generation times from this study for sediment at Salar de Quisquiro. This collection highlights the variability in microbial activity across environments and a range of turnover times, from hours to years. Data are summarized in Table S6.

### 3.3 Relevance to planetary exploration

Hypersaline paleolake systems are among the most promising astrobiological targets. On Mars, strong geomorphological and mineralogical evidence points to sustained water activity (Bedford et al., 2026; Grotzinger et al., 2014), with evaporation-driven processes concentrating chemical species that are capable of supporting metabolism (Grotzinger et al., 2014; Schon et al., 2012; Vaniman et al., 2014). In these systems, lipids can persist under conditions that strongly degrade other biological molecules, while still recording evidence of active microbial metabolism. We demonstrate that short-duration incubation experiments, at the scale and duration theoretically compatible with rover- or lander-based instrumentation, can detect both lipid biomarkers and active biosynthesis. This approach builds upon analytical capabilities already demonstrated by NASA’s Sample Analysis at Mars (SAM) on *Curiosity,* that successfully identified simple aliphatic and aromatic organic molecules in Gale crater (Eigenbrode et al., 2018) and could be adapted to analyze the isotopic enrichment of lipids following an incubation period. Additionally, the European Space Agency’s (ESA) Rosalind Franklin rover, currently planned for launch in 2028, will explore a region where ancient aqueous deposits may have been buried beneath volcanic materials, potentially shielding organic biosignatures from Mars’s harsh surface. The rover will carry the Mars Organic Molecule Analyzer (MOMA), which combines gas chromatography-mass spectrometry and laser desorption mass spectrometry to characterize organic molecules in subsurface samples (Goesmann et al., 2017). Our results provide a framework for extending these capabilities beyond the detection of preserved organic material to investigating ongoing or recent microbial activity *in situ*.

## 4 Conclusions

Tracking deuterium uptake into newly synthesized bacterial lipids during LH-SIP incubations constrains apparent microbial generation times and can distinguish active from fossilized lipids in low-biomass environments. The average bacterial generation times we calculated from two locations within Salar de Quisquiro are 144 ± 6 and 693 ± 30 days, with compound-specific generation times ranging from 24 days to ∼3.3 years. These results provide the first estimates of bacterial lipid turnover in a hypersaline environment from incubations performed *in situ* and highlight the potential for *in situ* lipid-based tests of biological activity on Mars and beyond.

## Acknowledgments

This work was supported by the NASA Exobiology grant #80NSSC23K1353 and the New Hampshire Space Grant Consortium (NHSGC) by NASA to Dartmouth College. Samples at Salar de Quisquiro were collected with permission from the Lickan Antay de Toconao community. We thank Emma Gehringer and Jackson Gosler for field assistance; Ann Pearson and the Harvard Lab for Molecular Biogeochemistry and Organic Geochemistry for GC-MS access; Xiahong Feng and the Dartmouth Stable Isotope Laboratory for water isotope analysis; and the University of Colorado Boulder Earth Systems Stable Isotope Lab (CUBES-SIL) Core Facility (RRID:SCR_019300) for analytical contributions.

## Availability Statement

All data and code pertaining to this manuscript are available and archived in Figshare as Atacama Lipid SIP: Hydrogen Stable Isotope Probing of Lipids in the Atacama Desert. The repository includes data sets of fatty acid lipid abundances and hydrogen isotope composition used for growth-rate calculations, uncertainty propagation and sensitivity analyses, as well as R scripts used for hydrogen isotope corrections.

## References

Acuña, M. H., Connerney, J. E. P., Wasilewski, P., Lin, R. P., Anderson, K. A., Carlson, C. W., McFadden, J., Curtis, D. W., Mitchell, D., Rème, H., Mazelle, C., Sauvaud, J. A., d’Uston, C., Cros, A., Médale, J. L., Bauer, S. J., Cloutier, P., Mayhew, M., Winterhalter, D., & Ness, N. F. (1998). Magnetic field and plasma observations at Mars: Initial results of the Mars Global Surveyor mission. Science, 279(5357), 1676–1680. 10.1126/science.279.5357.1676

Aerts, J. W., Riedo, A., Melton, D. J., Martini, S., Flahaut, J., Meierhenrich, U. J., Lindner, R., & Ehrenfreund, P. (2020). Biosignature analysis of Mars soil analogs from the Atacama Desert: Challenges and implications for future missions to Mars. Astrobiology, 20(6), 766–784. 10.1089/ast.2019.2063

Amundson, R., Dietrich, W., Bellugi, D., Ewing, S., Nishiizumi, K., Chong, G., Owen, J., Finkel, R., Heimsath, A., Stewart, B., & Caffee, M. (2012). Geomorphologic evidence for the late Pliocene onset of hyperaridity in the Atacama Desert. Geological Society of America Bulletin, 124(7-8), 1048–1070. 10.1130/B30445.1

Aránguiz-Acuña, A., Alday-Galleguillos, G., Pérez, D. H., Chávez, R. O., Olea, M., de Toconao, C. L. A., Prieto, M., Figueroa, V., Espíndola, C., Tejerina, A., Galleguillos, F., Sanzana, C., Núñez, L., & Loyola, R. (2024). Spatial and temporal heterogeneity of depositional environment and vegetational cover in a salt flat of the Lickan Antay Territory of Toconao, Northern Chile. Progress in Physical Geography: Earth and Environment, 49(1-2), 3–23. 10.1177/03091333241306660

Bedford, C. C., Ravanis, E., Wiens, R. C., Clavé, E., Aramendia, J., Madariaga, J. M., Moreland, E., Connell, S., Jones, A., Horgan, B., Forni, O., Garczynski, B., Schröder, S., Williford, K., Kah, L., Stack, K., Mandon, L., Cousin, A., Beck, P., et al. (2026). Lake- and groundwater-associated alteration of the olivine-rich Margin unit in Jezero crater, Mars. Communications Earth & Environment, 7, Article 728. 10.1038/s43247-026-03997-9

Briggs, D. E. G., & Summons, R. E. (2014). Ancient biomolecules: Their origin, fossilization, and role in revealing the history of life. BioEssays, 36(5), 482–490. 10.1002/bies.201300160

Caro, T. A., Kashyap, S., Brown, G., Chen, C., Kopf, S. H., & Templeton, A. S. (2024). Single-cell measurement of microbial growth rate with Raman microspectroscopy. FEMS Microbiology Ecology, 100(9), fiae110. 10.1093/femsec/fiae110

Caro, T. A., McFarlin, J. M., Jech, S., Fierer, N., & Kopf, S. (2023). Hydrogen stable isotope probing of lipids demonstrates slow rates of microbial growth in soil. Proceedings of the National Academy of Sciences, 120(5), Article e2211625120. 10.1073/pnas.2211625120

Caro, T. A., McFarlin, J. M., Maloney, A. E., Jech, S. D., Barker, A. J., Douglas, T. A., Barbato, R. A., & Kopf, S. H. (2025). Microbial resuscitation and growth rates in deep permafrost: Lipid stable isotope probing results from the Permafrost Research Tunnel in Fox, Alaska. Journal of Geophysical Research: Biogeosciences, 130(9), Article e2025JG008759. 10.1029/2025JG008759

Carr, M. H., & Head, J. W. (2010), Geologic history of Mars. Earth and Planetary Science Letters, 294(*3-4*), 185–203, 10.1016/j.epsl.2009.06.042.

Carrier B. L., Beaty D. W., Meyer M. A., Blank J. G., Chou L., DasSarma S., Des Marais D. J., Eigenbrode J. L., Grefenstette N. et al. (2020). Mars Extant Life: What’s Next? Conference Report. Astrobiology. 20(6):785–814. 10.1089/ast.2020.2237.

Chen, H., & Jiang, J. (2017). Lipid accumulation mechanisms in auto- and heterotrophic microalgae. Journal of Agricultural and Food Chemistry, 65(37), 8099–8110. 10.1021/acs.jafc.7b03495

Chwastek, G., Surma, M. A., Rizk, S., Grosser, D., Lavrynenko, O., Rucińska, M., Jambor, H., & Sáenz, J. (2020). Principles of Membrane Adaptation Revealed through Environmentally Induced Bacterial Lipidome Remodeling. Cell Reports, 32(12), 108165. 10.1016/j.celrep.2020.108165

Delgado, F., & Pavez, A. (2015). New insights into La Pacana caldera inner structure based on a gravimetric study (central Andes, Chile). Andean Geology, 42(3), 313–328. 10.5027/andgeoV42n3-a02

Ebeling, A. M., Oerter, E. J., Valley, J. W., & Amundson, R. (2016). Relict soil evidence for profound Quaternary aridification of the Atacama Desert, Chile. Geoderma, 267, 196–206. 10.1016/j.geoderma.2015.12.010

Eigenbrode, J. L., Summons, R. E., Steele, A., Freissinet, C., Millan, M., Navarro-González, R., Sutter, B., McAdam, A. C., Franz, H. B., Glavin, D. P., Archer, P. D., Jr., Mahaffy, P. R., Conrad, P. G., Hurowitz, J. A., Grotzinger, J. P., Gupta, S., Ming, D. W., Sumner, D. Y., Szopa, C., et al. (2018). Organic matter preserved in 3-billion-year-old mudstones at Gale crater, Mars. Science, 360(6393), 1096–1101. 10.1126/science.aas9185

Finkel, P. L., Carrizo, D., Parro, V., & Sánchez-García, L. (2023). An Overview of Lipid Biomarkers in Terrestrial Extreme Environments with Relevance for Mars Exploration. Astrobiology 23, 563–604. 10.1089/ast.2022.0083

Flahaut, J., Martinot, M., Bishop, J. L., Davies, G. R., & Potts, N. J. (2017). Remote sensing and in situ mineralogic survey of the Chilean salars: An analog to Mars evaporate deposits? Icarus, 282, 152–173. 10.1016/j.icarus.2016.09.041

Fukushi, K., Sekine, Y., Sakuma, H., Morida, K., & Wordsworth, R. (2019). Semiarid climate and hyposaline lake on early Mars inferred from reconstructed water chemistry at Gale. Nature Communications, 10(1), Article 4896. 10.1038/s41467-019-12871-6

Gardeweg, M., & Ramírez, C.F. (1987). La Pacana caldera and the Atana Ignimbrite — a major ash-flow and resurgent caldera complex in the Andes of northern Chile. Bulletin of Volcanology 49, 547–566. 10.1007/BF01080449

Georgiou, C. D., & Deamer, D. W. (2014). Lipids as Universal Biomarkers of Extraterrestrial Life. Astrobiology, 14(6), 541–549. 10.1089/ast.2013.1134

Gibson, J. A. E., Miller, M. R., Davies, N. W., Neill, G. P., Nichols, D. S., & Volkman, J. K. (2005). Unsaturated diether lipids in the psychrotrophic archaeon Halorubrum lacusprofundi. Systematic and Applied Microbiology, 28(1), 19–26. 10.1016/j.syapm.2004.09.004

Goesmann, F., Brinckerhoff, W. B., Raulin, F., Goetz, W., Danell, R. M., Getty, S. A., Siljeström, S., Mißbach, H., Steininger, H., Arevalo, R. D., Buch, A., Freissinet, C., Grubisic, A., Meierhenrich, U. J., Pinnick, V. T., Stalport, F., Szopa, C., Vago, J. L., Lindner, R., Schulte, M. D., Brucato, J. R., Glavin, D. P., Grand, N., Li, X., Van Amerom, F. H. W. and the MOMA Science Team (2017). The Mars Organic Molecule Analyzer (MOMA) instrument: Characterization of organic material in Martian sediments. Astrobiology, 17(6-7), 655–685. 10.1089/ast.2016.1551

Griffiths, M. J., Hille, R. P., & Harrison, S. T. L. (2010). Selection of Direct Transesterification as the Preferred Method for Assay of Fatty Acid Content of Microalgae. Lipids, 45, 1053–1060. 10.1007/s11745-010-3468-2

Grotzinger, J. P., Sumner, D. Y., Kah, L., Stack, K., Gupta, S., Edgar, L., Rubin, D., Lewis, K., Schieber, J., Mangold, N., & MSL Science Team. (2014). A habitable fluvio-lacustrine environment at Yellowknife Bay, Gale Crater, Mars. Science, 343(6169), 1242777. 10.1126/science.1242777

Harris, C. M., Kopf, S., Amenabar, M. J., Boyd, E. S., Feng, X., Pearson, A., & Leavitt, W. D. (2026). Lipid hydrogen stable isotope probing reveals archaeal lipid turnover in hot spring sediments. Journal of Geophysical Research: Biogeosciences, 131(10). 10.1029/2026JG010076

Harris, C. M., Maclay, M. T., Lutz, K. A., Nathan, V., Ortega Dominguez, N. A., Leavitt, W. D., & Palucis, M. C. (2022). Remote and in-Situ characterization of Mars analogs: Coupling scales to improve the search for microbial signatures on Mars. Frontiers in Astronomy and Space Sciences, 9, Article 849078. 10.3389/fspas.2022.849078

Hartley, A. J., & Chong, G. (2002). Late Pliocene age for the Atacama Desert: Implications for the desertification of western South America. Geology, 30(1), 43–46. 10.1130/0091-7613(2002)030<0043:LPAFTA>2.0.CO;2

Harvey, H.R., Fallon, R.D., Patton, J.S., 1986. The effect of organic matter and oxygen on the degradation of bacterial membrane lipids in marine sediments. Geochimica et Cosmochimica Acta 50, 795–804. 10.1016/0016-7037(86)90355-8

Harwood, J. L., & Russell, N. J. (1984). Lipids in plants and microbes. George Allen & Unwin.

Hays, L. E., Voytek, M. A., & New, M. H. (2016). 2015 NASA Astrobiology Strategy Document and the Exploration of Mars. 1912, 2065. https://astrobiology.nasa.gov/nai/media/medialibrary/2015/10/NASA_Astrobiology_Strategy_2015_151008.pdf

Huguet, A., Meador, T. B., Laggoun-Défarge, F., Könneke, M., Wu, W., Derenne, S., & Hinrichs, K.-U. (2017). Production rates of bacterial tetraether lipids and fatty acids in peatland under varying oxygen concentrations. Geochimica et Cosmochimica Acta, 203, 103–116. 10.1016/j.gca.2017.01.012

Kay, S. M., Coira, B. L., Caffe, P. J., & Chen, C.-H. (2010). Regional chemical diversity, crustal and mantle sources and evolution of central Andean Puna plateau ignimbrites. Journal of Volcanology and Geothermal Research, 198(1-2), 81–111. 10.1016/j.jvolgeores.2010.08.013

Kopec, B. G., Feng, X., Posmentier, E. S., Chipman, J. W., & Virginia, R. A. (2018). Use of principal component analysis to extract environmental information from lake water isotopic compositions. Limnology and Oceanography, 63(*3*), 1340–1354. 10.1002/lno.10776

Kopf, S. H., McGlynn, S. E., Green-Saxena, A., Guan, Y., Newman, D. K., & Orphan, V. J. (2015). Heavy water and 15N labelling with NanoSIMS analysis reveals growth rate-dependent metabolic heterogeneity in chemostats. Environmental Microbiology, 17(*7*), 2542–2556. 10.1111/1462-2920.12752

Kopf, S. H., Sessions, A. L., Cowley, E. S., Reyes, C., Van Sambeek, L., Hu, Y., Orphan, V.J., Kato, R., & Newman, D.K. (2016). Trace incorporation of heavy water reveals slow and heterogeneous pathogen growth rates in cystic fibrosis sputum. Proceedings of the National Academy of Sciences, 113(*2*), E110–E116. 10.1073/pnas.1512057112

Lange, M., Habekost, M., Eisenhauer, N., Roscher, C., Bessler, H., Engels, C., Oelmann, Y., & Scheu, S. (2014). Biotic and abiotic properties mediating plant diversity effects on soil microbial communities in an experimental grassland. 10.1371/journal.pone.0096182

Lengger, S. K., Hopmans, E. C., Sinninghe Damsté, J. S., and Schouten, S. (2012). Comparison of extraction and work up techniques for analysis of core and intact polar tetraether lipids from sedimentary environments. Organic Geochemistry 47, 34–40. 10.1016/j.orggeochem.2012.02.009

Levin G.V. & Straat P.A. (2016) The Case for Extant Life on Mars and Its Possible Detection by the Viking Labeled Release Experiment. Astrobiology, 16(10):798–810. 10.1089/ast.2015.1464.

Li B., Li Z., Sun X., Wang Q., Xiao E., & Sun W. (2018). DNA-SIP Reveals the Diversity of Chemolithoautotrophic Bacteria Inhabiting Three Different Soil Types in Typical Karst Rocky Desertification Ecosystems in Southwest China. Microbial Ecology, 76(4), 976–990. 10.1007/s00248-018-1196-y.

Lindsay, J. M., de Silva, S., Trumbull, R., Emmermann, R., & Wemmer, K. (2001). La Pacana caldera, N. Chile: A re-evaluation of the stratigraphy and volcanology of one of the world’s largest resurgent calderas. Journal of Volcanology and Geothermal Research, 106(1-2), 145–173. 10.1016/S0377-0273(00)00270-5

Lipp, J. S., Morono, Y., Inagaki, F., & Hinrichs, K.-U. (2008). Significant contribution of Archaea to extant biomass in marine subsurface sediments. Nature, 454(7207), 991–994. 10.1038/nature07174

Martínez-Pabello, P. U., Colín-García, M., Zorzano, M.-P., Fairén, A. G., Aguilar, E. E., Sánchez-García, L., Martin-Torres, J., Basapathi Raghavendra, J., Benítez-Irigoyen, G., Izquierdo-León, A., & Carrizo, D. (2026). Lipid biomarkers in microbialites from a maar lake: An astrobiological study of biomarker preservation under Mars analog conditions. Astrobiology, 26(5), 331–352. 10.1177/15311074261443811

Morales, M. S., Christie, D. A., Villalba, R., Argollo, J., Rodríguez-Catón, M., Soliz-Gamboa, C. C., Alvarez, C., & Rivera, A. A. (2023). Drought increase since the mid-20th century in the northern South American Altiplano revealed by a 389-year precipitation record. Climate of the Past, 19(2). 10.5194/cp-19-457-2023

Murphy, A. E., Uckert, K., Hand, K. P., Bhartia, R., Bykov, S. V., Hickman-Lewis, K., Jakubek, R. S., Lee, C., McCubbin, F. M., Minitti, M. E., Pascuzzo, A., Siljeström, S., Sharma, S., Steele, A., Williford, K. H., Abbey, W., Asher, S. A., Barnes, R., Barr, P. A., et al. (2026). Spatially distributed complex organic matter detected in an ancient river valley in Jezero crater, Mars. Science Advances, 12(26), Article eadx0047. 10.1126/sciadv.adx0047

Neveu, M., Hays, L. E., Voytek, M. A., New, M. H., & Schulte, M. D. (2018). The ladder of life detection. Astrobiology, 18(11), 1375–1402.10.1089/ast.2017.1773

Orosei, R., Lauro, S. E., Pettinelli, E., Cicchetti, A., Coradini, M., Cosciotti, B., Di Paolo, F., Flamini, E., Mattei, E., Pajola, M., Soldovieri, F., Cartacci, M., Cassenti, F., Frigeri, A., Giuppi, S., Martufi, R., Masdea, A., Mitri, G., Nenna, C., Noschese, R., Restano, M., & Seu, R. (2018). Radar evidence of subglacial liquid water on Mars. Science, 361(6401), 490–493. 10.1126/science.aar7268

Paris, E. R., Arandia-Gorostidi, N., Klempay, B., Bowman, J. S., Pontefract, A., Elbon, C. E., Glass, J. B., Ingall, E. D., Doran, P. T., Som, S. M., Schmidt, B. E., & Dekas, A. E. (2023). Single-cell analysis in hypersaline brines predicts a water-activity limit of microbial anabolic activity. Science Advances, 9(51), eadj3594. 10.1126/sciadv.adj3594

Risacher, F., Alonso, H., & Salazar, C. (2003). The origin of brines and salts in Chilean salars: a hydrochemical review. Earth-Science Reviews, 63(3–4), 249–293. 10.1016/S0012-8252(03)00037-0

Rousk, J., & Bååth, E. (2011). Growth of saprotrophic fungi and bacteria in soil. FEMS Microbiology Ecology, 78(1), 17–30. 10.1111/j.1574-6941.2011.01106.x

Royer, C., Poulet, F., Wiens, R. C., Montmessin, F., Beck, P., Beyssac, O., Clavé, É., Dehouck, E., Fouchet, T., Johnson, J. R., Mandon, L., Bernard, S., Caravaca, G., le Mouélic, S., Pilorget, C., Quantin-Nataf, C., Maurice, S., & Cousin, A. (2025). The mineralogical composition of Jezero Crater Western Fan: Multigaussian modeling of Perseverance/SuperCam near-infrared observations and overview of major units. Icarus, 434, Article 116538. 10.1016/j.icarus.2025.116538

Sánchez-García, L., Aeppli, C., Parro, V., Fernández-Remolar, D., García-Villadangos, M., Chong-Diaz, G., Blanco, Y., & Carrizo, D. (2018). Molecular biomarkers in the subsurface of the Salar Grande (Atacama, Chile) evaporitic deposits. Biogeochemistry 140, 31–52. 10.1007/s10533-018-0477-3

Schimmelmann, A., Sessions, A. L., & Mastalerz, M. (2006). Hydrogen isotopic (D/H) composition of organic matter during diagenesis and thermal maturation. Annual Review of Earth and Planetary Sciences, 34, 501–533. 10.1146/annurev.earth.34.031405.125011

Schon, S.C., Head, J.W. & Fassett, C.I. (2012). An overfilled lacustrine system and progradational delta in Jezero Crater, Mars: Implications for Noachian climate. Planetary and Space Science, 67(1), 28–45.10.1016/j.pss.2012.02.003

Stoertz, G. E., & Ericksen, G. E. (1974). *Geology of salars in northern Chile* (U.S. Geological Survey Professional Paper 811). U.S. Geological Survey. 10.3133/pp811.

Sutter B., Dalton J. B., Ewing S. A., Amundson R., McKay C.P. (2007) Terrestrial analogs for interpretation of infrared spectra from the Martian surface and subsurface: Sulfate, nitrate, carbonate, and phyllosilicate-bearing Atacama Desert soils. Journal of Geophysical Research: Biogeosciences, 112 (G4), Article G04S10. 10.1029/2006JG000313

Tanaka, K. L., Skinner, J. A., Jr., Dohm, J. M., Irwin, R. P., III, Kolb, E. J., Fortezzo, C. M., Platz, T., Michael, G. G., & Hare, T. M. (2014). *Geologic map of Mars* (Scientific Investigations Map 3292). U.S. Geological Survey. 10.3133/sim3292

Vaniman, D. T., Bish, D. L., Ming, D. W., Bristow, T. F., Morris, R. V., Blake, D. F., Chipera, S. J., Morrison, S. M., Treiman, A. H., Rampe, E. B., MSL Science Team, et al. (2014). Mineralogy of a mudstone at Yellowknife Bay, Gale crater, Mars. Science, 343(6169):1243480. 10.1126/science.1243480.

Volkman, J. K., Johns, R. B., Gillan, F. T., & Perry, G. J. (1980). Microbial lipids of an intertidal sediment. Fatty acids and hydrocarbons. Geochimica et Cosmochimica Acta, 44(8), 1133–1143.10.1016/0016-7037(80)90067-8

Wang, B., Teng, Y., Yao, H., & Christie, P. (2021) Detection of functional microorganisms in benzene [a] pyrene-contaminated soils using DNA-SIP technology. Journal of Hazardous Materials, 407, Article 124788.10.1016/j.jhazmat.2020.124788.

Wegener, G., Bausch, M., Holler, T., Thang, N. M., Prieto Mollar, X., & Kellermann, M. Y. (2012). Assessing sub-seafloor microbial activity by combined stable isotope probing with deuterated water and 13C-bicarbonate: Microbial carbon assimilation in the sub-seafloor. Environmental Microbiology, 14(*6*), 1517–1527. 10.1111/j.1462-2920.2012.02739.x

White, D. C., Davis, W. M., Nickels, J. S., King, J. D., Bobbie, R. J. (1979). Determination of the sedimentary microbial biomass by extractable lipid phosphate. Oecologia 40, 51–62. 10.1007/BF00388810

Wierzchos, J., Davila, A. F., Artieda, O., Cámara-Gallego, B., de los Ríos, A., Nealson, K. H., Valea, S., García-González, M. T., & Ascaso, C. (2013). Ignimbrite as a substrate for endolithic life in the hyper-arid Atacama Desert: Implications for the search for life on Mars. Icarus, 224(2), 334–346. 10.1016/j.icarus.2012.06.009

Wilhelm, M. B., Davila, A. F., Eigenbrode, J. L., Parenteau, M. N., Jahnke, L. L., & Liu, X.-L. (2017). Xeropreservation of functionalized lipid biomarkers in hyperarid soils in the Atacama Desert. Organic Geochemistry, 103, 97–104. 10.1016/j.orggeochem.2016.10.015

Willers, C., Jansen van Rensburg, P. J., & Claassens, S. (2015). Phospholipid fatty acid profiling of microbial communities—A review of interpretations and recent applications. Journal of Applied Microbiology, 119(5), 1207–1218. 10.1111/jam.12902

Wu, W., Meador, T., & Hinrichs, K.-U. (2018). Production and turnover of microbial organic matter in surface intertidal sediments. Organic Geochemistry, 121, 104–113. 10.1016/j.orggeochem.2018.04.006

Yang, C., Hua, Q., & Shimizu, K. (2000). Energetics and carbon metabolism during growth of microalgal cells under photoautotrophic, mixotrophic and cyclic light-autotrophic/dark-heterotrophic conditions. Biochemical Engineering Journal, 6(2), 87–102. 10.1016/S1369-703X(00)00080-2

Zhou, A., Weber, Y., Chiu, B. K., Elling, F. J., Cobban, A. B., & Pearson, A. (2020). Energy flux controls tetraether lipid cyclization in Sulfolobus acidocaldarius. Environmental Microbiology, 22, 343–353. 10.1111/1462-2920.14851

