## Supplementary Material for "Detecting Lipid Biosynthesis in an Atacama Salar by *In Situ* Lipid Stable Isotope Probing"

Corresponding author: Andrea Chen *andrea.e.chen.gr@dartmouth.edu*

### Supplementary Tables

***Table S1.***
Physical and geochemical measurements at Sites A and B.

| **Brine Chemistry** | **Site A** | **Site B** |
| --- | --- | --- |
| Temp (°C) | 23.9 ± 0.1 | 26.4 ± 0.1 |
| pH | 7.5 ± 0.1 | 7.4 ± 0.1 |
| Salinity (ppt) | 98.6 ± 0.1 | 129.9 ± 0.1 |
| DO (mg $L^{-1}$) | 3.6 ± 0.01 | 2.9 ± 0.01 |
| SpC (mS $cm^{-1}$) | 1.3 ± 0.1 | 1.6 ± 0.1 |
| **Major Ions (mg/L)** | | |
| $CaCO_3$ | 536 ± 4 | 570 ± 4 |
| $SiO_2$ | 70 ± 2 | 71 ± 2 |
| $SO_4^{2-}$ | $(2.633 ± 0.057) x 10^3$ | $(1.933 ± 0.058) x 10^3$ |
| $NO_3^-$ | 4 ± 1 | 5 ± 1 |
| $O_2^-$ | $(5 ± 0.6) x 10^{-3}$ | $(7 ± 0.6) x 10^{-3}$ |
| $Mg^{2+}$ | $(1.634 ± 0.012) x 10^3$ | $(0.958 ± 0.012) x 10^3$ |
| $Fe^{2+}$ | $(46 ± 1) x 10^{-3}$ | $(51 ± 1) x 10^{-3}$ |
| $H_2S/HS^-$ | 30 ± 5 | 155 ± 5 |

***Table S2.***

$\Delta^2H$ enrichment (ppm) for fatty acids relative to the start of the incubation. The enrichment was used to calculate the abundance-weighted growth rates (μ, $day^{-1}$) and apparent generation times ($T_G$, days). Values are shown for individual time points and integrated over time points 1 and 2, with these limits representing the maximum lipid biosynthesis rate and minimum generation time. Error in $\Delta^2H$ is propagated across biological and experimental replication, and error in rates and generation times reflects the uncertainty in isotopic measurements.

| | | **Total Lipid $\Delta^2H$ (ppm)** | | **μ ($years^{-1}$)** | | **$T_G$ (days)** | | |
|---|---|---|---|---|---|---|---|---|
| **Site** | **Compound** | **t1** | **t2** | **t1** | **t2** | **t1** | **t2** | **Average** |
| A | *n*-$C_{16:0}$ | 25.00 ± 3.34 | 37.49 ± 1.29 | 4.85 ± 0.40 | 3.65 ± 0.26 | 52 ± 4 | 69 ± 9 | 35 ± 6 |
| | $C_{16:1}$ cis-9 | 14.36 ± 5.04 | 23.90 ± 4.72 | 2.77 ± 0.23 | 2.31 ± 0.16 | 91 ± 7 | 109 ± 14 | 55 ± 10 |
| | $C_{18:1}$ cis-9 | 13.39 ± 2.44 | 17.75 ± 1.84 | 2.59 ± 0.22 | 1.72 ± 0.12 | 98 ± 8 | 147 ± 18 | 74 ± 13 |
| | $C_{18:1}$ cis-11 | 37.54 ± 3.40 | 53.23 ± 5.82 | 7.36 ± 0.61 | 5.24 ± 0.37 | 34 ± 4 | 48 ± 6 | 24 ± 4 |
| | $C_{18:2}$ cis-9,12 | 1.28 ± 1.56 | 3.67 ± 2.46 | 0.25 ± 0.02 | 0.35 ± 0.03 | 1032 ± 57 | 716 ± 40 | 358 ± 49 |
| | **Wt. Mean** | 22.41 ± 1.13 | 33.29 ± 1.20 | 3.09 ± 0.27 | 2.28 ± 0.02 | 149 ± 6 | 139 ± 5 | 144 ± 6 |
| B | *n*-$C_{16:0}$ | 16.72 ± 1.96 | 15.99 ± 3.74 | 3.25 ± 0.27 | 1.55 ± 0.11 | 78 ± 5 | 163 ± 12 | 82 ± 8 |
| | $C_{16:1}$ cis-9 | 8.97 ± 3.78 | 9.73 ± 2.80 | 1.73 ± 0.14 | 0.94 ± 0.07 | 146 ± 10 | 269 ± 19 | 135 ± 14 |
| | $C_{18:1}$ cis-9 | 5.24 ± 1.12 | 8.42 ± 1.25 | 1.01 ± 0.08 | 0.81 ± 0.06 | 250 ± 19 | 311 ± 39 | 155 ± 29 |
| | $C_{18:1}$ cis-11 | 14.05 ± 2.91 | 26.06 ± 4.32 | 2.73 ± 0.23 | 2.54 ± 0.18 | 93 ± 7 | 100 ± 12 | 50 ± 10 |
| | $C_{18:2}$ cis-9,12 | 1.34 ± 1.24 | 1.09 ± 1.29 | 0.26 ± 0.02 | 0.11 ± 0.01 | 981 ± 58 | 2408 ± 134 | 1210 ± 96 |
| | **Wt. Mean** | 9.95 ± 1.11 | 10.44 ± 1.14 | 1.41 ± 0.01 | 0.82 ± 0.01 | 324 ± 15 | 1061 ± 44 | 693 ± 30 |

***Table S3.***

Abundance-weighted growth rates ($\mu$, $days^{-1}$) and apparent generation times ($T_G$, days) for each incubation location, integrated over the two time points. Error is propagated across biological and experimental replication, and error in the growth rates and generation times reflect the uncertainty in the isotopic measurements.

| Site | Time Point | Lipid $\Delta^2H$ (ppm) | $\mu$ ($years^{-1}$) | $T_G$ (days) |
| --- | --- | --- | --- | --- |
| A | t1 | 22.41 ± 1.13 | 3.09 ± 0.03 | 149 ± 6 |
| | t2 | 33.29 ± 1.20 | 2.28 ± 0.02 | 139 ± 5 |
| | **Average** | 27.85 ± 1.16 | 2.69 ±0.02 | 144 ± 6 |
| B | t1 | 9.95 ± 1.11 | 1.41 ± 0.01 | 324 ± 15 |
| | t2 | 10.44 ± 1.14 | 0.82 ± 0.01 | 1061 ± 44 |
| | **Average** | 10.20 ± 1.13 | 1.11 ± 0.01 | 693 ± 30 |

***Table S4.***

$\Delta^2H$ enrichment (ppm) for compound specific FAMEs in the freeze-killed and live unlabeled controls, relative to the start of the incubation. Error is propagated across biological and analytical replication.

| Site | Compound | Type | Lipid $\Delta^2H$ (ppm) t2 | Type | Lipid $\Delta^2H$ (ppm) t2 |
| --- | --- | --- | --- | --- | --- |
| A | *n*-$C_{16:0}$ | Kill-Control | -0.02 ± 1.80 | Live-Control | -0.16 ± 0.57 |
| | $C_{16:1}$ cis-9 | | 1.28 ± 0.93 | | 0.40 ± 0.94 |
| | $C_{18:1}$ cis-9 | | -1.38 ± 0.65 | | 0.76 ± 0.62 |
| | $C_{18:1}$ cis-11 | | 1.25 ± 1.19 | | -0.34 ± 1.80 |
| | $C_{18:2}$ cis-9,12 | | -1.51 ± 1.26 | | 3.59 ± 1.68 |
| | **Wt. Mean** | | 0.48 ± 0.04 | | 0.35 ± 0.06 |
| B | *n*-$C_{16:0}$ | Kill-Control | 1.05 ± 1.99 | Live-Control | -2.47 ± 1.98 |
| | $C_{16:1}$ cis-9 | | -0.75 ± 1.77 | | -0.19 ± 2.00 |
| | $C_{18:1}$ cis-9 | | -0.35 ± 0.94 | | -0.90 ± 1.59 |
| | $C_{18:1}$ cis-11 | | -0.47 ± 1.98 | | -0.02 ± 1.24 |
| | $C_{18:2}$ cis-9,12 | | -0.08 ± 1.27 | | -4.14 ± 1.85 |
| | **Wt. Mean** | | -0.16 ± 0.05 | | -1.72 ± 0.03 |

***Table S5.***

Summary data for *in situ* LH-SIP experiments on salar sediments at Sites A and B, including the relative abundance (%), $\delta^2H$ composition (‰) for compound-specific FAMEs, and the abundance-weighted mean $\delta^2H$. The five most abundant FAMEs (each >5% relative abundance) are shown. Errors are propagated across biological and analytical replication.

| Site | Type | Time Point | Relative Abundance (%) | | | | | Lipid $\delta^2H$ (‰) | | | | | Wt. Mean |
|---|---|---|---|---|---|---|---|---|---|---|---|---|---|
| | | | $n$-$C_{16:0}$ | $C_{16:1}$ cis-9 | $C_{18:1}$ cis-9 | $C_{18:1}$ cis-11 | $C_{18:2}$ cis-9,12 | $n$-$C_{16:0}$ | $C_{16:1}$ cis-9 | $C_{18:1}$ cis-9 | $C_{18:1}$ cis-11 | $C_{18:2}$ cis-9,12 | |
| A | Control-Kill | 0 | 27 ± 1 | 22 ± 2 | 9 ± 1 | 28 ±1 | 15 ± 2 | -3 ± 54 | -96 ± 41 | -56 ± 40 | 78 ± 33 | -154 ± 15 | -28 ± 4 |
| | | 2 | 27 ± 1 | 25 ± 1 | 9 ± 1 | 32 ±1 | 7 ± 1 | -4 ± 42 | -88 ± 23 | -65 ± 44 | 86 ± 55 | -164 ± 32 | -12 ± 4 |
| | Control-Live | 0 | 29 ± 1 | 27 ± 1 | 9 ± 1 | 26 ± 1 | 9 ± 1 | -164 ± 10 | -174 ± 2 | -124 ± 3 | -160 ± 4 | -198 ± 3 | -165 ± 1 |
| | | 2 | 28 ± 1 | 28 ± 1 | 8 ± 2 | 27 ± 2 | 9 ± 1 | -165 ± 8 | -171 ± 5 | -120 ± 12 | -162 ± 10 | -175 ± 3 | -163 ± 1 |
| | Experiment | 0 | 31 ± 2 | 25 ± 1 | 11 ± | 27 ± 1 | 7 ± 1 | -119 ± 19 | -138 ± 14 | -114 ± 36 | -44 ± 40 | -168 ± 20 | -108 ± 2 |
| | | 1 | 29 ± 2 | 25 ± 2 | 10 ± | 27 ± 1 | 9 ± 2 | 42 ± 51 | -46 ± 53 | -28 ± 57 | 197 ± 78 | -160 ± 29 | 36 ± 6 |
| | | 2 | 29 ± 2 | 25 ± 1 | 10 ± | 27 ± 1 | 9 ± 1 | 122 ± 39 | 15 ± 57 | -0.2 ± 72 | 298 ± 123 | -144 ± 15 | 106 ± 7 |
| B | Control-Kill | 0 | 15 ± 2 | 16 ± 2 | 7 ± 2 | 29 ± 1 | 33 ± 2 | 0.3 ± 36 | -92 ± 21 | -64 ± 80 | -30 ± 61 | -162 ± 14 | -81 ± 4 |
| | | 2 | 13 ± 2 | 14 ± 2 | 7 ± 1 | 29 ± 1 | 37 ± 1 | 7 ± 2 | -97 ± 76 | -67 ± 35 | -33 ± 50 | -162 ± 14 | -86 ± 3 |
| | Control-Live | 0 | 17 ± 2 | 16 ± 1 | 8 ± 1 | 27 ± 1 | 32 ± 2 | -110 ± 15 | -145 ± 15 | -106 ± 12 | -147 ± 4 | -165 ± 6 | -143 ± 1 |
| | | 2 | 17 ± 2 | 17 ± 2 | 8 ± 1 | 29 ± 1 | 29 ± 1 | -126 ± 21 | -146 ± 15 | -112 ± 23 | -147 ± 4 | -191 ± 56 | -154 ± 3 |
| | Experiment | 0 | 17 ± 2 | 16 ± 2 | 8 ± 1 | 26 ± 1 | 34 ± 2 | -84 ± 26 | -133 ± 12 | -117 ± 30 | -57 ± 13 | -163 ± 11 | -114 ± 2 |
| | | 1 | 18 ± 2 | 19 ± 1 | 6± 1 | 33 ± 1 | 24 ± 2 | 23 ± 87 | -75 ± 34 | -84 ± 33 | 33 ± 27 | -154 ± 14 | -41 ± 4 |
| | | 2 | 16 ± 1 | 17 ± 1 | 9 ± 1 | 27 ± 1 | 35 ± 1 | 19 ± 84 | -70 ± 62 | -63 ± 36 | 110 ± 49 | -156 ± 13 | -40 ± 6 |

***Table S6.***

Comparison of turnover times for lipids ($^2H_2O$-SIP) and DNA (DNA-SIP) (data summarized in Figure 4). The table includes studies from terrestrial soils, tundra, permafrost cores, and hot spring sediments. The salar incubations in this study are the first to report *in situ* generation times for bacterial fatty acids in a hypersaline system.

| Environment | Sample Description | Compound | Turnover | Method | Reference |
| --- | --- | --- | --- | --- | --- |
| Salar Sediments | Surface salt crust (Atacama Desert) | Fatty Acid Methyl Esters | 144 days to 693 days | $^2H_2O$ -SIP | ***This study*** |
| Hot Spring Sediment | High temperature, circumneutral springs | BP-0 to -2 | 8-20 years, >40 years | $^2H_2O$-SIP | Harris et al. (2026) |
| Forest | Boreal (N. Minnesota); Temperate (N. Arizona); Tropical (Puerto Rico) | Microbial DNA | 2 to 37 days | $H_2^{18}O$-DNA qSIP | Wang et al. (2021) |
| | Ponderosa pine; mixed conifer (N. Arizona) | Microbial DNA | 3 to 34 days | IRMS-enabled $H_2^{18}O$-DNA SIP | Li et al. (2018) |
| | Conifer forest (Boulder, CO) | Fatty Acid Methyl Esters | 14 days | $^2H_2O$-SIP | Caro et al. (2023) |
| Grassland | High desert grassland (N. Arizona) | Microbial DNA | 6 to 27 days | IRMS-enabled $H_2^{18}O$-DNA SIP | Li et al. (2018) |
| | Prairie grassland at Marshall Mesa (Boulder, CO) | Fatty Acid Methyl Esters | 19 days | $^2H_2O$-SIP | Caro et al. (2023) |
| Tundra | Arctic Tundra (Alaska) | Microbial DNA | 11 to 48 days | $H_2^{18}O$-DNA qSIP | Wang et al. (2021) |
| | Alpine tundra at Niwot Ridge (Ward, CO) | Fatty Acid Methyl Esters | 45 days | $^2H_2O$-SIP | Caro et al. (2023) |
| Permafrost | Permafrost cores (Fox, Alaska) | Fatty Acid Methyl Esters | 91 to 338 days | $^2H_2O$-SIP | Caro et al. (2025) |

#### Supplementary Figures

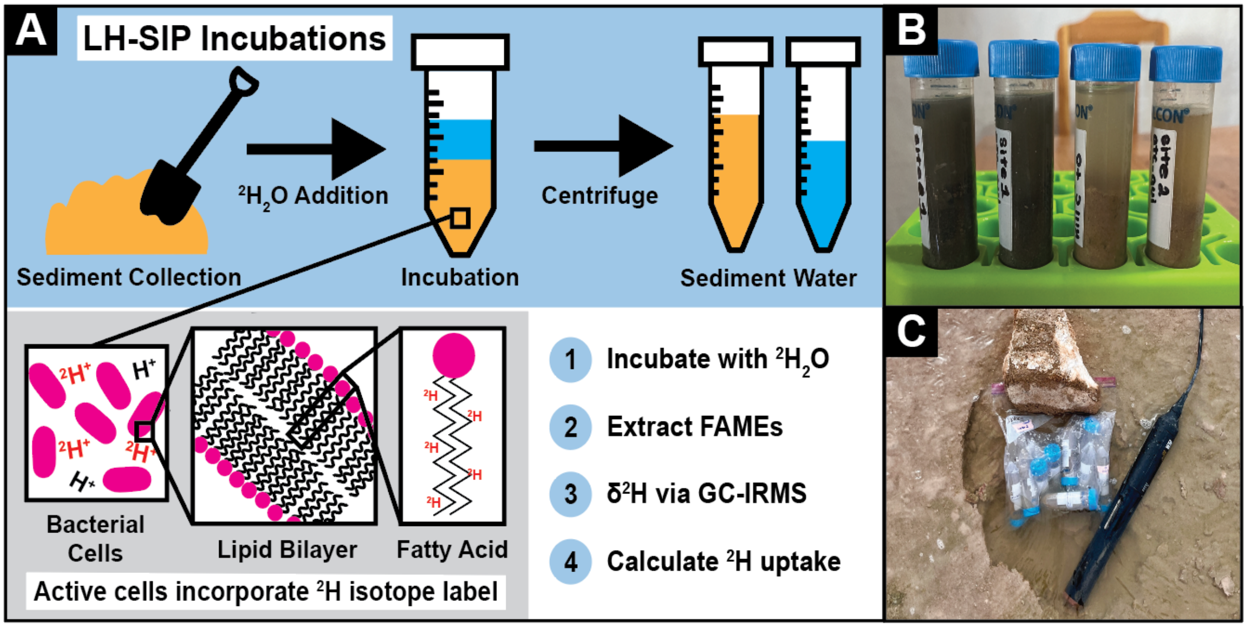


***Figure S1.***

(A) Schematic illustrating the incubation setup and laboratory analysis for LH-SIP activity assays. Active cells incorporate the $^2H$ label into newly synthesized lipids. Lipids are extracted from the sediment and transesterified to FAMEs, and their hydrogen isotope composition ($\delta^2H$) is measured by GC-P-IRMS to quantify $^2H$ uptake. (Modified from Harris et al., 2026 and Kopf et al., 2015). (B) Collected samples are incubated with $^2H_2O$ in sealed tubes. (C) Sample tubes were submerged in the salar water and incubated in the field. A YSI multiprobe sonde monitors geochemical parameters throughout the incubation.

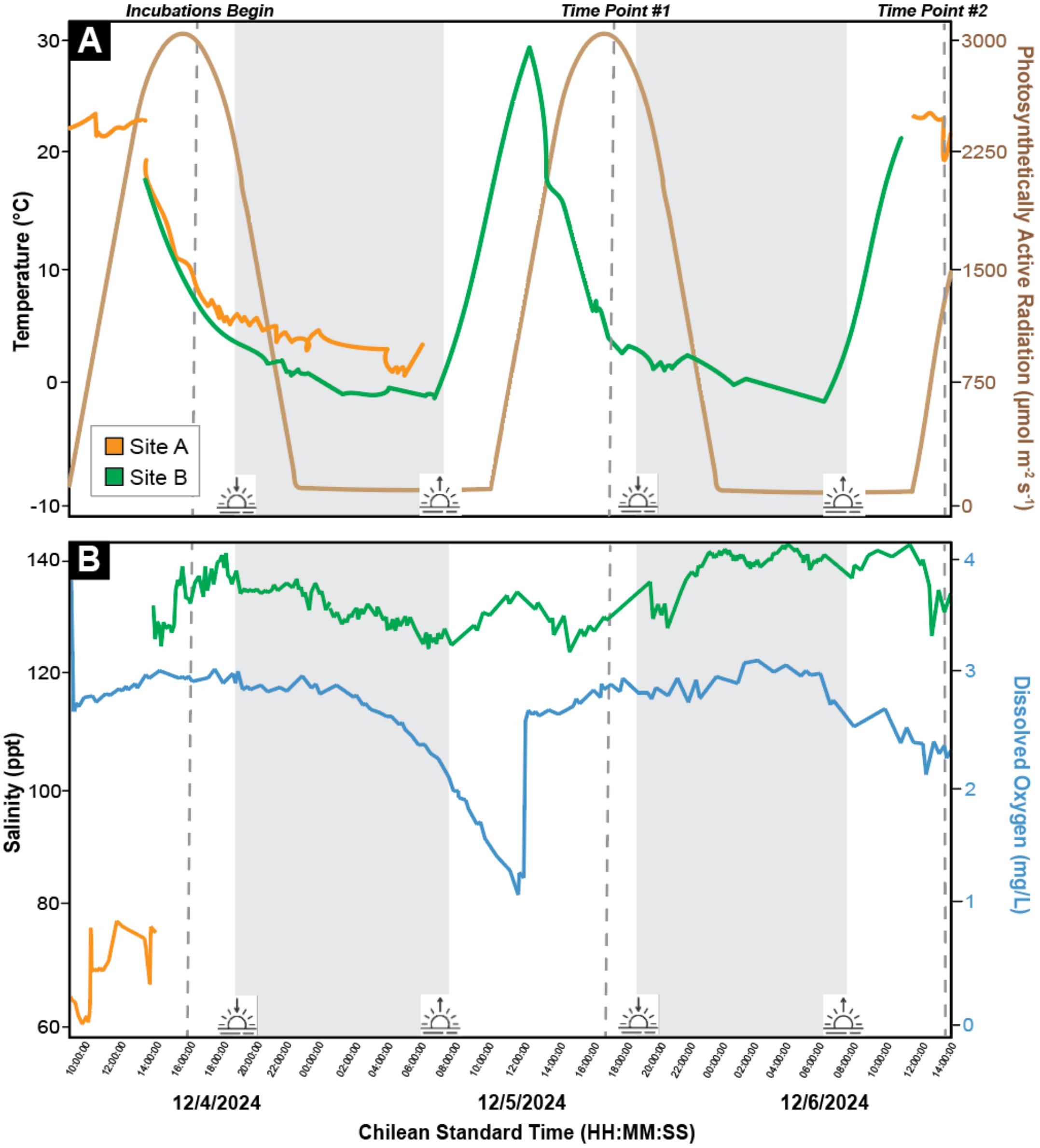



***Figure S2.***

Temperature and photosynthetically active radiation (PAR) profiles during the incubation. Vertical dashed lines indicate the start of the incubation and the times at which samples were taken. Light gray solid lines indicate the timing of sunrise and sunset. (A) Temperature profiles are shown for Site A (orange) and Site B (green). The battery of the HOBO temperature logger died during logging, which accounts for the gap in temperature data on December $5^{th}$ for Site A. The photosynthetically active radiation (400 to 700 nm; µmol photons $m^{-2}$ $s^{-1}$) is the maximum potential incoming radiation (brown; Supplementary Information S5). (B) Salinity for Site A (orange) and Site B (green). Only one YSI multiprobe sonde was available to monitor salinity, so it was moved between sites, which accounts for the gap in salinity data. Dissolved oxygen (blue; mg/L) was measured with the YSI multiprobe sonde.

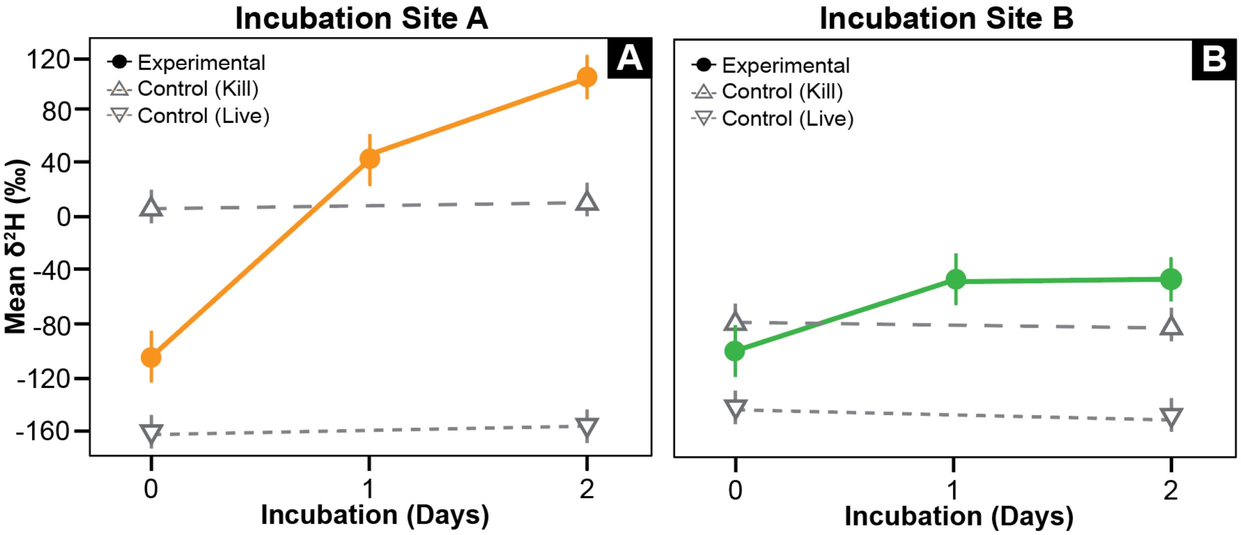


***Figure S3.***

$\delta^2H$ composition (‰) of fatty acids over the SIP incubation for experimental samples and controls (freeze-killed and unlabeled), as abundance-weighted means across compounds. After 2-day incubations, lipids were enriched by (A) 214 ± 9 ‰ at Site A and (B) 74 ± 8 ‰ at Site B relative to the starting composition at time point 0. Killed controls are enriched relative to both the live controls and experimental samples at time zero and is discussed in Supplementary Text S6.

### Supplementary Text

#### S1. Correcting for the isotopic composition of the derivatizing agent

Fatty acid esters, (e.g., phospholipids, glycolipids, and triglycerides) can be converted to fatty acid methyl esters (FAMEs) via base-catalyzed transesterification in anhydrous methanol. Sodium methoxide, the active transesterification reagent, is produced by reacting anhydrous methanol (MeOH) with sodium hydroxide (NaOH). The isotopic contribution from the anhydrous methanol produced from this process must be corrected for. The isotopic composition of the anhydrous methanol is determined by derivatizing phthalic acid to its methyl ester using hydrochloric acid catalysis. The isotopic enrichment of the phthalic acid is determined by IRMS as detailed in the Materials and Methods. The correction to the FAME measurement is applied by accounting for the contributions from the alkyl component (FAME) and methyl component.

Eq. (S1)

$$^2F_{FAME} = {}^2F_{alk} \cdot x_{alk} + {}^2F_{me} \cdot x_{me}$$

$^2F_{FAME}$ is the fractional abundance of $^2H$ in the FAME, $^2F_{alk}$ is the fractional abundance $^2H$ in the alkyl chain, and $^2F_{me}$ denotes the fractional abundance of $^2H$ in the methyl group. The mass fractions of the hydrogen in the alkyl and methyl groups are represented by $x_{alk}$ and $x_{me}$, respectively.

#### S2. Error propagation for growth rates and generation times

Uncertainty in growth rate and generation times ($\sigma$) depends on the uncertainty in each input parameter. Fatty acid growth rates ($\mu$, $years^{-1}$) and corresponding generation times ($T_G$, days) were calculated from $^2H_2O$ SIP experiments using an exponential incorporation model detailed in Caro et al., 2023.

Eq. (S2)

$$r = -\frac{1}{\tau} \cdot ln \frac{F_t - \alpha \cdot F_L}{F_0 - \alpha \cdot F_L}$$

To calculate the uncertainty in the growth rate $\mu$ ($\sigma_\mu$), we used a combination of partial derivatives and standard propagation rules. The final expression incorporates the analytical uncertainty of the isotopic measurements for lipid compounds at time 0 ($F_0$), at time t ($F_t$) and in the labeling solution ($F_L$), as well as variability in the assimilation efficiency ($\alpha$). The uncertainty at time t ($\sigma_{Ft}$) was assessed as the standard error of each individual peak isotopic measurements after applying corrections. The assimilation efficiency of the label, $\alpha$, represents the fraction of lipid-bound hydrogen derived from water rather than from other source. We estimate the uncertainty in assimilation efficiency by values reported in the literature for heterotrophic organisms.

Eq. (S3)

$$\sigma_\mu = \sqrt{\frac{\sigma_{F_0}^2 \cdot (\alpha F_L - F_t)^2 + \sigma_{F_T}^2 \cdot (F_0 - \alpha F_L)^2 + (F_0 - F_t)^2 \cdot (F_L^2 \cdot \sigma_\alpha^2 + \alpha^2 + \sigma_{F_L}^2)}{t^2 \cdot (F_0 - \alpha F_L)^2 \cdot (\alpha F_L - F_t)^2}}$$

The generation time is defined as $T_G = \frac{\ln(2)}{\mu}$, with the uncertainty ($\sigma_{T_G}$) propagated using the derivative.

Eq. (S4)

$$\sigma_{T_G} = \frac{\ln(2)}{\mu^2} \cdot \sigma_\mu$$

These calculations were applied to sampling replicates for each time point and for analysis replicates by GC-P-IRMS. Propagated standard errors were calculated using weighted variances that include both measurement error and variability among replicates.

#### S3. Assessing the detection limit and sensitivity of LH-SIP incubations

To estimate the minimum detectable enrichment of $^2H$ in lipids, or the smallest $F_t$ that would yield a statistically resolvable growth rate, we propagated the uncertainty of $\mu$ ($\sigma_\mu$). We defined the detection limit as the minimum value of $F_t$ at which the growth rate will fall within the 95% confidence interval, (i.e. exceeding twice its propagated uncertainty, $\mu > 2\sigma\mu$). The maximum value of $F_t$ is the maximum achievable enrichment in newly synthesized lipids, resulting in a range from $F_0$ and $\alpha F_L$. We determined that lipids must be enriched by at least 0.472 ppm $^2H$, equivalent to a ~3‰ increase in $\delta^2H$, over the incubation for the growth rate ($\mu$) to be significantly different from zero at the 95% confidence level.

To assess the overall sensitivity of our LH-SIP experiments, we performed an analysis to determine the minimum growth rates and maximum generation times that could be detected with our experimental setup. In this study, we determined the incorporation of a $^2H$ tracer into fatty acids during lipid biosynthesis, as detailed in Caro et al. (2023) and Kopf et al. (2016).

Eq. (S5)

$$F_t - F_0 = (1 - e^{-rt}) \cdot (\alpha \cdot F_L - F_0)$$

During this sensitivity analysis, we modeled theoretical $^2H$ enrichment in lipids over time for a range of labeling strengths and $^2H$ incorporation, as detailed in Harris et al. (2026). We performed separate simulations with the two labeling solutions achieved in this study: $F_L$ = 0.24 atom % $^2H$ (the labeling strength achieved at Site B) and $F_L$ = 0.29 atom % $^2H$ (the labeling strength achieved at Site A). For each simulation, we calculated the incubation time necessary to detect growth for a given generation time. We consider lipid $^2H$ enrichments ($\Delta^2H$) equivalent to $\delta^2H$ increases of 10‰ to 1,000‰ relative to VSMOW, which spans the analytical sensitivity of typical GC-P-IRMS methods (Harris et al., 2026). We also consider incubation times of 0.01 days (~15 minutes) to 100 days. Results are shown in Figure S5.

Under the conditions achieved in our experiments ($F_L$ = 0.24 and 0.29 atom % $^2H$ at Sites B and A, respectively) the detectable generation times ranged from 2 to 1,361 days (3.72 years) at Site B and 2 to 1,670 days (4.57 years) at Site A. These results define the range of generation times that can be resolved with our $^2H_2O$-SIP procedure in salar sediment and help constrain the detection limits of this approach in low-activity environments.

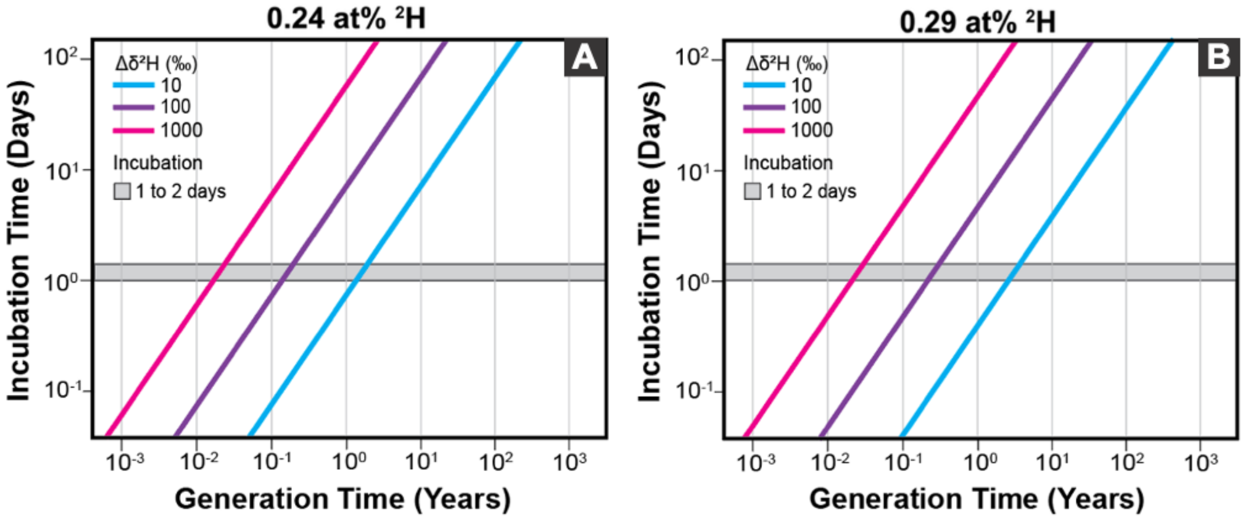



***Figure S4.***

Sensitivity analysis to determine the incubation time necessary to detect growth by microbes with generation times in the range of $10^{-3}$ to 1000 years. We simulated labeling solutions with two $F_L$ values: (A) 0.24 at% $H_2$ (2,370 ppm $^2H$), the label strength achieved at Site B, and (B) 0.29 at % $H_2$ (2,860 ppm $^2H$), the label strength achieved at Site A. Values denote calculations for a range of lipid $^2H$-enrichments ($F_t$ values of +10 to +1,000 ‰). Gray shaded regions highlight generation times detectable over 2 days, as performed in this study. Given the parameters in this study, we can detect generation times of up to 1,670 days (4.57 years) for Site A and 1,361 days (3.72 years) at Site B.

#### S4. Lipid composition during incubation

To assess whether shifts in lipid composition during the incubation were within measurement error, we performed a Welch’s unequal-variance t-test for each compound, computed from the mean relative abundances and the standard error of the means (SEMs).

Eq. (S6)

$$t = \frac{\bar{x}_1 - \bar{x}_2}{\sqrt{SEM_1^2 + SEM_2^2}}$$

To determine the test statistic (t), we calculated the difference between the mean relative abundances being compared ($\bar{x}$) and divided it by the standard error of that difference (Eq. S6).

The degrees of freedom (v) were approximated using the Welch–Satterthwaite approximation (Eq. S7).

Eq. (S7)

$$v \approx \frac{5\left(\frac{s_1^2}{n_1}+\frac{s_2^2}{n_2}\right)^2}{\frac{\left(s_1^2/n_1\right)^2}{n_1-1}+\frac{\left(s_2^2/n_2\right)^2}{n_2-1}}$$

Two-sided p-values were obtained from the t distribution with ν degrees of freedom. Comparisons were made between time 0 and at each time point for experimental samples and for both controls. When the p-value was ≥ 0.05, no significant change in relative abundance was detected, and the change was considered to be within measurement error.

While our 2-day incubation was well suited to detect the active, faster-growing fraction of the community, it was not optimized to capture the full range of growth rates expected in hypersaline systems, where doubling times can span from ~1 to ~23 days (Oren, 1990). Extending these incubations could better constrain growth rates for the slow-growing and potentially dormant fraction of the community, but potentially at the cost of reduced sensitivity to fast growers whose lipids would approach label saturation. Therefore, a time series (e.g., 0.5, 2, 7, and 30 days) rather than a single longer endpoint could bracket generation times from hours to weeks within the same experiment and distinguish fast-cycling membrane lipids from slower turnover pools.

#### S5. Photosynthetically active radiation (PAR) model

Due to the limited weather stations near Salar de Quisquiro, we estimated energy availability for phototrophs using modeled solar radiation data. Specifically, we applied the phytotools R package (Silsbe & Malkin, 2015), which was designed to simulate the maximum photosynthetically active radiation (PAR) for a given time and location. PAR represents the portion of solar radiation (400–700 nm) used in photosynthesis, making it more biologically focused metric than general UV indices. The incident function in the phytotools package allows for high resolution (e.g., 5-minute intervals), which we used to match the resolution of the YSI multiprobe sensor over the incubation period. While this approach does not account for short-term variability such as cloud cover, it provides a useful estimate of maximum energy availability for phototrophic organisms.

#### S6. Overall enrichment of killed controls

Freeze-killed controls showed a $^2H$ enrichment relative to both unlabeled controls and experimental samples at time zero (Figure S3). Since the change in $\delta^2H$ is calculated relative to time zero within each incubation type, this offset is not visible in Figure 3. One potential explanation is that killing was delayed, since controls could not be autoclaved until samples were shipped back to the laboratory, so microbes may have remained active in the presence of $^2H_2O$ before killing. Any biosynthetic activity during this period would incorporate the deuterated label into fatty acids and raise $\delta^2H$ values above those of the unlabeled controls. Incomplete killing, in which a fraction of cells or enzymes survived freezing, is another possibility, particularly in salar sediments, where halophilic microbes are adapted to tolerate both osmotic and freeze-thaw stress. Residual $^2H_2O$ carried through the extraction workflow may also have raised measured $\delta^2H$ values. However, killed controls showed no further enrichment after 2 days, which indicates that the offset was established at time zero rather than accumulating during the incubation and therefore does not affect our $^2H$-uptake calculations.

#### References


Caro, T. A., McFarlin, J. M., Jech, S., Fierer, N., & Kopf, S. (2023). Hydrogen stable isotope probing of lipids demonstrates slow rates of microbial growth in soil. *Proceedings of the National Academy of Sciences, 120*(5), Article e2211625120. https://doi.org/10.1073/pnas.2211625120

Caro, T. A., McFarlin, J. M., Maloney, A. E., Jech, S. D., Barker, A. J., Douglas, T. A., Barbato, R. A., & Kopf, S. H. (2025). Microbial resuscitation and growth rates in deep permafrost: Lipid stable isotope probing results from the Permafrost Research Tunnel in Fox, Alaska. *Journal of Geophysical Research: Biogeosciences, 130*(9), Article e2025JG008759. https://doi.org/10.1029/2025JG008759

Harris, C. M., Kopf, S., Amenabar, M. J., Boyd, E. S., Feng, X., Pearson, A., & Leavitt, W. D. (2026). Lipid hydrogen stable isotope probing reveals archaeal lipid turnover in hot spring sediments. *Journal of Geophysical Research: Biogeosciences, 131*(10). https://doi.org/10.1029/2026JG010076

Kopf, S. H., Sessions, A. L., Cowley, E. S., Reyes, C., Van Sambeek, L., Hu, Y., Orphan, V.J., Kato, R., & Newman, D.K. (2016). Trace incorporation of heavy water reveals slow and heterogeneous pathogen growth rates in cystic fibrosis sputum. *Proceedings of the National Academy of Sciences, 113(2),* E110–E116. https://doi.org/10.1073/pnas.1512057112

Li B., Li Z., Sun X., Wang Q., Xiao E., & Sun W. (2018). DNA-SIP Reveals the Diversity of Chemolithoautotrophic Bacteria Inhabiting Three Different Soil Types in Typical Karst Rocky Desertification Ecosystems in Southwest China. *Microbial Ecology, 76*(4), 976-990. https://doi.org/10.1007/s00248-018-1196-y.

Oren, A. Thymidine incorporation in saltern ponds of different salinities: Estimation of in situ growth rates of halophilic archaeobacteria and eubacteria (2019). *Microbial Ecology 19*, 43–51. https://doi.org/10.1007/BF02015052

Silsbe, G., & Malkin, S. (2015). *Phytotools: Phytoplankton production tools.* Zenodo. https://doi.org/10.5281/zenodo.17335

Wang, B., Teng, Y., Yao, H., & Christie, P. (2021) Detection of functional microorganisms in benzene [a] pyrene-contaminated soils using DNA-SIP technology. *Journal of Hazardous Materials, 407*, Article 124788.https://doi.org/10.1016/j.jhazmat.2020.124788.
